# NetComplex: estimating protein complex expression across transcriptomic and proteomic data

**DOI:** 10.64898/2026.12.15.773794

**Authors:** Zihao Chen, Zhifeng Wang, Dmitrij Frishman

## Abstract

**Background:** Protein complexes are fundamental functional units of cellular processes, yet their expression remains challenging to estimate from transcriptomic data. Existing gene-set scoring methods treat complexes as unordered gene lists and overlook the protein-protein interaction (PPI) topology among complex members.

**Methods:** We developed NetComplex, a sample-specific protein-complex scoring framework that rank-normalizes gene expression within each sample, propagates the signal over a reference PPI network using random walk with restart, and summarizes propagated scores across complex members. We benchmarked NetComplex against eight scoring methods (and two single-cell methods) in seven analyses, using ten CPTAC cohorts with matched RNA and protein profiles (1,023 samples), TCGA data from 14 cancer types (5,735 samples), 76 survival cohorts (15,142 samples), and two interferon-stimulation single-cell datasets (76,036 cells).

**Results:** NetComplex showed the highest concordance with matched proteomic sample structure and outperformed comparators in cohort-level paired comparisons. This advantage was retained across the STRING, BioGRID, and HuRI networks, Complex Portal annotations, and most complex-size strata. Ablation analyses indicated that both generic smoothing and PPI topology contributed to the gain. NetComplex also achieved the highest tumor-normal discrimination and separated interferon-stimulated from control cells for stimulus-responsive complexes. In multi-omics analyses, rank-fusion and multilayer extensions yielded nominally stronger survival separation than single-omic scores.

**Conclusions:** By integrating PPI topology, NetComplex generates sample-specific protein-complex scores that are more concordant with matched proteomic sample structure than those of conventional gene-set methods and can be applied to bulk, single-cell, and multi-omics data.

**Key Points:**

- NetComplex estimates sample-specific protein-complex scores by rank-normalizing gene expression, propagating it over a protein–protein interaction network with random walk with restart, and averaging over complex members.
- Across ten CPTAC cohorts, transcriptomics-based NetComplex scores showed the highest concordance with matched proteomic sample structure among nine scoring methods.
- The advantage was retained across PPI resources, complex annotations and most complex-size strata, and NetComplex also performed well in tumor-normal discrimination, single-cell interferon response detection and multi-omics integration.
- NetComplex computes scores independently for each sample and is available as an open-source Python package.

## 1. Introduction

The functional work of a cell is carried out not by individual genes but by protein complexes (1). Estimating the abundance of protein complexes in each sample could help identify which complexes are likely to drive disease, such as cancer. However, there is currently no broadly applicable high-throughput technology that directly quantifies the abundance of individual protein complexes across large numbers of samples or single cells. Considering widely available RNA-seq data, the expression values of subunit-encoding genes might provide an indirect yet scalable basis for inferring protein complex expression scores.

Previous studies (2,3) have therefore relied on gene-set enrichment methods, such as ssGSEA (4), applied to RNA-seq data to derive protein complex expression scores for each sample. However, these approaches have important limitations. First, most methods represent a complex as an unordered collection of genes and therefore do not incorporate the physical interaction topology among its subunits. Second, their scores are derived directly from the observed expression values or ranks of complex members, without borrowing information from their interaction neighborhoods. This may limit score stability when individual subunits are weakly measured, missing, or affected by technical noise, particularly in sparse single-cell data. Third, they generally do not provide an explicit framework for integrating matched RNA and protein measurements into a shared complex-level representation.

These limitations can be addressed by integrating curated protein complex annotations with PPI-based network propagation. Curated databases such as CORUM (5) provide experimentally supported subunit compositions, and PPI databases such as STRING provide global maps of protein association (6). Here we present NetComplex, a network-informed framework for sample-specific protein complex scoring. NetComplex uses within-sample rank normalization to reduce sensitivity to expression scale and random walk with restart (RWR) to incorporate expression signals from PPI neighbors. The propagated scores are then averaged across available complex members. We evaluate NetComplex against eight scoring methods using matched RNA-proteome cohorts as the primary benchmark, together with tumor-normal, pan-cancer, prognostic, single-cell, and multi-omics datasets. Beyond NetComplex itself, this evaluation design provides a reusable way to benchmark complex-scoring methods in the absence of direct measurements of complex abundance.

## 2. Methods

### 2.1. Bulk and single-cell data preprocessing

The analyses comprised six data categories (**Tables S1, S2,** and **S3**). First, the primary matched-proteome benchmark included 1,023 matched transcriptomic and proteomic samples from ten CPTAC tumor cohorts (7). Second, tumor-normal discrimination was evaluated in 615 matched tumor-normal pairs from 14 TCGA cancer types (8). Third, pan-cancer organization was assessed in 5,735 tumor-only samples from 14 TCGA cancer types. Fourth, prognosis analyses were performed across 76 expression cohorts comprising 15,142 samples with survival information from 12 cancer types. These cohorts were obtained from CPTAC (7), TCGA (8), GEO (9), ArrayExpress (10), cBioPortal (11), CGGA (12) and HCCDB (13). Fifth, multi-omics survival analyses were conducted using matched RNA–protein profiles with available survival data from five CPTAC cancer types (GBM, PDAC, LUAD, LUSC, and KIRC; n = 501). Finally, 76,036 cells from two interferon-stimulation single-cell RNA-sequencing datasets, GSE96583 and GSE226572, were used for single-cell evaluation. Bulk RNA-seq and microarray expression data were obtained from the sources listed above (**Tables S1** and **S2**). Then, all downloaded gene expression matrices were log-transformed. Single-cell RNA-seq count matrices from GSE226572 and GSE96583 (**Table S3**; **Supplementary Note 1**) were processed in Seurat package (14).

### 2.2. Protein complex and PPI data

We obtained protein complex definitions from two curated resources: the CORUM database (5) (human; version: 5.3) and the Complex Portal (15) (human; version: 2026-01-14). For each database, complexes containing at least one subunit present in the bulk RNA-seq data were retained. After deduplication, this produced 4,923 CORUM complexes and 2,233 Complex Portal complexes.

Three human protein–protein interaction networks were considered. The default network was derived from STRING (human; version: 12) (6). We retained STRING interactions with a combined score >700, yielding 232,790 edges in the final gene-level PPI network. For robustness analysis, we additionally included BioGRID physical interactions (human; version: 4.4.228) (16) with 809,943 edges, and the HuRI (Human Reference Interactome) (17) with 51,553 edges.

### 2.3. NetComplex framework

#### 2.3.1. Overview of NetComplex

NetComplex assigns sample-specific protein-complex scores in three steps: within-sample rank normalization of gene expression, random walk with restart on a fixed reference PPI network, and arithmetic mean aggregation of the propagated scores of available complex members. Scores are computed independently for each sample. An optional extension integrates matched transcriptomic and proteomic data (**Supplementary Note 2**).

#### 2.3.2. Sample-specific network propagation

For each sample, gene expression values were transformed into within-sample rank scores to reduce the influence of differences in expression scale across samples. The rank-normalized score of gene *i* in sample *s* was calculated as:

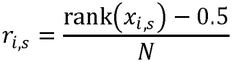

where *x_i,s_* denotes the expression value of gene *i* in sample *s*, rank (*x_i,s_*) denotes its rank among all genes within sample *s*, and *N* is the total number of genes in the expression matrix. This transformation generated values in the interval (0,1).

The PPI network was represented as an undirected and unweighted network. All genes in the expression matrix were retained as network nodes. PPIs were retained only when both interacting genes were present in the expression matrix. Self-loops and duplicate interactions were removed. Thus, genes with no retained PPIs were retained as isolated nodes.

For each sample *s*, the rank-normalized scores of all genes were arranged into the vector *R_s_*, whose *i*-th element was *r_i,s_*. For each non-isolated gene *i*, the normalized PPI weight assigned to a direct interaction partner *j* was defined as:

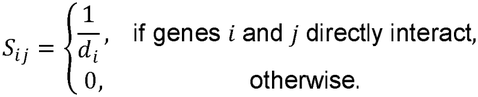

where *d_i_* is the number of direct PPI partners of gene *i*. Therefore, all direct partners of a gene contributed equally, and the total weight assigned to its partners was one. The resulting normalized PPI matrix was denoted by *S*.

Network propagation was performed separately for each sample using a random-walk-with-restart procedure:

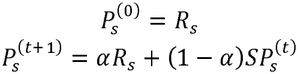

where 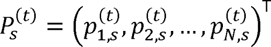 is the vector of propagated gene scores in sample *s* at iteration *t*, and 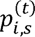 is the propagated score of gene *i*. 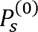 is the initial score vector, which equals *R_s_*, and α is the restart probability. For each non-isolated gene, the term 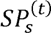 represents the average propagated score of its direct PPI partners. The default value of restart probability was set to α=0.3.

Iterations were continued until the largest absolute change in propagated score between two consecutive iterations was smaller than 10^−4^, with a maximum of 1,000 iterations. For isolated genes, no network information was available. Therefore, their propagated scores were fixed at their original rank-normalized expression scores throughout the procedure:

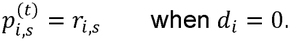

#### 2.3.3. Protein complex scoring

For complex *c* in sample *s*, the NetComplex score was calculated as the mean propagated score of its member genes:

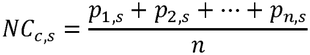

where *NC_c,s_* is the NetComplex score of complex *c* in sample *s*, *p_1,s_, p_2,s_, …, p_n,s_* are propagated scores of its available member genes, and *n* is the number of these genes. A higher NetComplex score indicates that the measurable members of a protein complex had higher network-propagated expression scores in the corresponding sample.

#### 2.3.4. Component ablation analyses

To assess the contribution of individual components of NetComplex, we constructed four ablated variants. In the noRWR variant, within-sample rank-normalized gene values were aggregated directly without network propagation. In the noRank variant, the within-sample rank-normalization step was omitted before network propagation. In the RewiredPPI variant, the original STRING network was replaced by degree-preserving rewired STRING networks, thereby retaining the degree distribution while disrupting the original network topology. Finally, in the PermutedRanks variant, the within-sample rank values were randomly permuted across genes before propagation on the original STRING network, disrupting the correspondence between gene-specific expression ranks and network positions. All variants used mean aggregation and the same annotations and evaluation procedures.

### 2.4. Benchmarking design and comparator methods

We compared NetComplex with eight approaches (**Table S4**) for converting gene-expression profiles into protein-complex-level representations: arithmetic mean (Mean), minimum expression (Min), z-score-based aggregation (Z-score), gene set variation analysis (GSVA) (18), single-sample gene set enrichment analysis (ssGSEA) (4), pathway level analysis of gene expression (PLAGE) (19), a network-weighted mean method (NetMean), and a PerPAS-inspired topology-aware method (PerPAS) (20). All methods were evaluated using the same expression matrices, complex definitions, and available complex members. The primary analyses used the STRING PPI network and CORUM complex annotation.

The most direct way to evaluate the accuracy of NetComplex and the comparator methods would be to compare their transcriptomics-based complex scores with the true abundance of each complex. Because large-scale measurements of protein complex abundance across many samples are not available, we used the proteomic data available for the ten CPTAC cohorts to derive proteomics-based complex scores. However, the proteomics-based complex scores depend on which scoring method is used to compute them, and this choice could bias the evaluation toward that method. We therefore computed proteomics-based complex scores with each of the nine methods (NetComplex and the comparator methods), using proteins quantified in every sample of each cohort and the same CORUM annotation, STRING network, and parameters. Each set of proteomics-based complex scores was then compared with the transcriptomics-based complex scores of all nine methods. Each comparison correlated the transcriptomics-based scores of one method with the proteomics-based scores of the same or another method, for example transcriptomics-based NetComplex scores with proteomics-based GSVA scores. If proteomics-based scores were an unbiased proxy for complex abundance, the same method should rank first regardless of which method generated them. For each comparison, the Spearman correlation between transcriptomics-based and proteomics-based scores was computed per complex across samples.

For matched-proteome concordance, we analyzed ten CPTAC tumor cohorts with paired transcriptomic and proteomic profiles. Each method was applied only to the transcriptomic expression data to generate a transcriptomics-based complex-score matrix. Within each cancer cohort, analyses were restricted to samples shared with the matched proteomic dataset and to complexes scored by all compared methods. Complexes were ranked by the coefficient of variation (CV) of their absolute scores across samples, and the top 5%, 10%, 15%, 20%, or 25% most variable complexes were retained. The selected transcriptomics-based complex-score matrix was centered and scaled before principal component analysis (PCA). In parallel, the matched proteomic abundance matrix was used directly as the benchmark: proteins with missing, non-finite, or zero-variance values were excluded, and the remaining protein-abundance features were centered and scaled before PCA. No protein expression matrix was re-scored by NetComplex or by comparator methods, and no CV-based feature selection was applied to the proteomic profiles. Sample configurations were represented by the first three principal components, and Euclidean distances between samples were calculated separately from the transcriptomics-based complex-score configuration and the matched proteomic configuration. Concordance was quantified using Spearman Mantel correlation between the two distance matrices and symmetric Procrustes correlation between the two three-dimensional sample configurations. As a gene-level reference, RNA expression was analyzed in the same way, using either all genes or the top-CV genes matched in number to the retained complexes. Methods were compared by paired Wilcoxon tests across the ten cohorts, with Benjamini–Hochberg adjustment.

To test whether the concordance depends on the actual subunit composition of the complexes, we generated random complexes by replacing the members of each CORUM complex with the same number of genes randomly drawn from expressed genes not annotated to any CORUM complex (50 random sets). Real and random complexes were scored and evaluated identically and compared by empirical p-values and a cohort-stratified rank test.

### 2.5. Single-cell extension and evaluation

We extended NetComplex to single-cell RNA-sequencing data using the cell-level expression profiles. NetComplex was compared with its noRWR and RewiredPPI controls, NetMean, PerPAS, GSVA, ssGSEA, AUCell (21), and UCell (22). Evaluation was performed in two single-cell datasets with interferon-response labels defined at the sample level. We used 27 interferon-related complexes as positive sets and 20 housekeeping complexes as negative control sets (**Table S5**). The primary endpoint was AUC for distinguishing cells from stimulated samples from cells from control samples using complex-derived scores. The analysis therefore evaluates whether complex-level representations retain condition-associated biology in sparse single-cell data.

### 2.6. Additional analyses and software implementation

Secondary validation by tumor-normal discrimination, pan-cancer organization and leave-one-dataset-out survival prediction is described in **Supplementary Note 3**. Robustness to the PPI network, complex annotation, complex size and feature-selection statistic (**Supplementary Note 4**), sensitivity to the restart probability and propagation depth (**Supplementary Note 5**) and score stability under cohort subsampling and expression noise (**Supplementary Note 6**) were assessed with the matched-proteome benchmark. Multi-omics survival analyses, the selection of illustrative examples, runtime benchmarking and the Python package are described in **Supplementary Notes 7–10**.

## 3. Results

### 3.1. NetComplex framework and study design

NetComplex integrates molecular expression profiles, a PPI network, and curated protein-complex annotations to generate sample-specific complex scores (**Fig. 1**). For each sample or cell, gene-expression values are first rank-normalized within the sample. The rank scores are then propagated on a fixed reference PPI network using RWR, and the propagated scores of available complex members are averaged to obtain a complex-level score.

**Figure 1.**
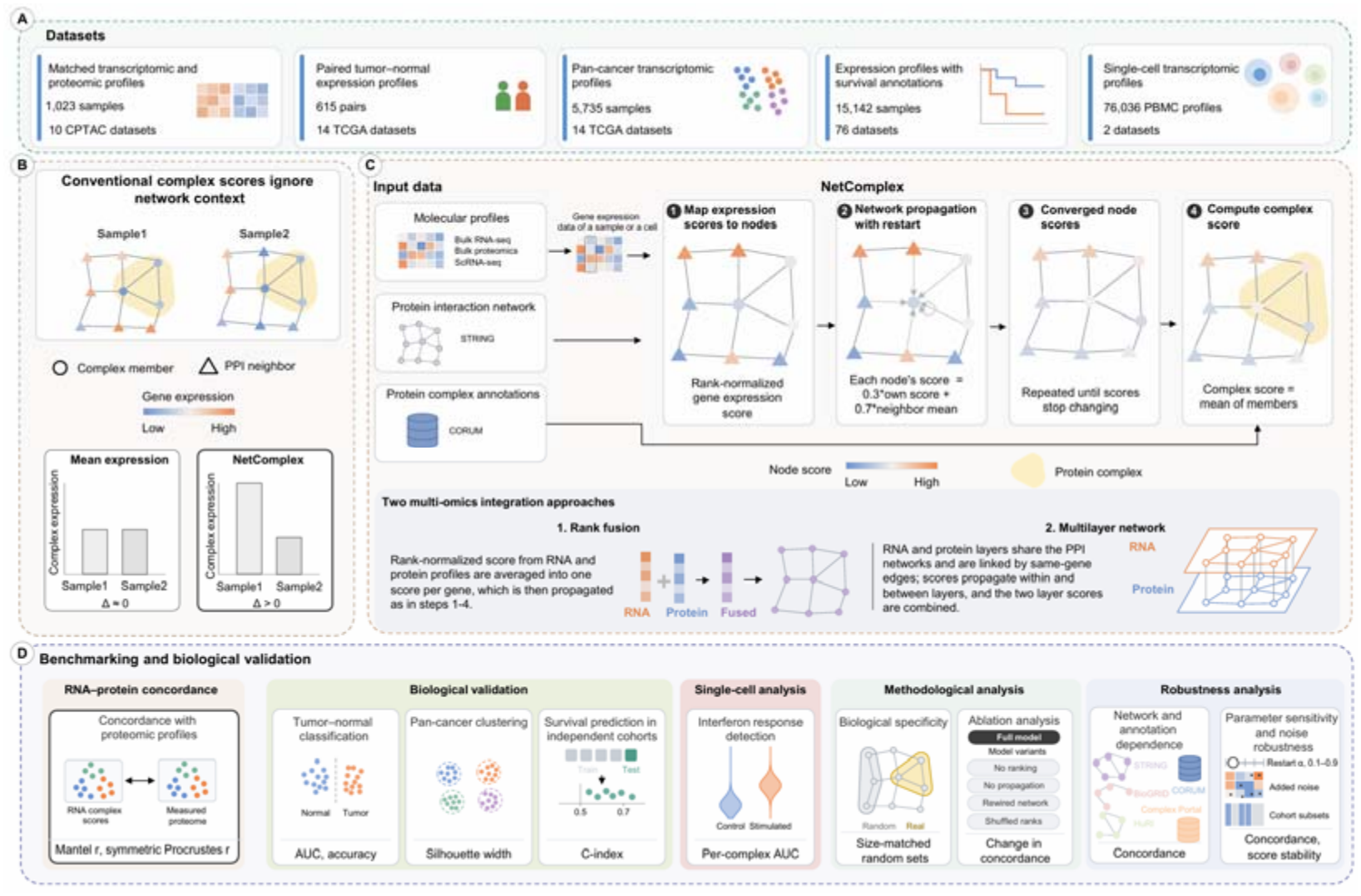
Overview of the NetComplex framework and hierarchical study design. (**A**) Data resources. The study included 1,023 tumors with matched RNA–protein data from ten CPTAC tumor cohorts for the primary cross-omics benchmark, 615 tumor-normal sample pairs with RNA-seq data from 14 TCGA cancer types, 5,735 tumor samples with RNA-seq data from 14 TCGA cancer types, 15,142 tumor samples from 76 datasets with RNA and survival data across 12 cancer types, and 76,036 peripheral blood mononuclear cells (PBMC) with single cell RNA-seq (scRNA-seq) data from two interferon-stimulation datasets. Samples may overlap between analyses. (**B**) Schematic illustration of the motivation. Complex members show similar expression in sample 1 and sample 2, so the mean expression of member genes does not differ between the samples (Δ ≈ 0). NetComplex instead detects a difference (Δ > 0) because the PPI neighbors of the complex are differentially expressed. (**C**) NetComplex integrates molecular expression profiles (bulk RNA-seq, bulk proteomics, or scRNA-seq) with a reference PPI network (STRING by default) and curated protein-complex annotations (CORUM by default). The workflow involves four steps: (1) map the rank-normalized expression scores onto the PPI network; (2) propagate the scores using random walk with restart, where each node combines its original expression score (weight: α = 0.3) with the mean propagated score of its neighbors (weight: 1 − α); (3) repeat the propagation until node scores converge (maximum absolute change < 10⁻L); and (4) calculate each protein-complex score as the mean of the converged scores of its available members. Node colors indicate node scores from low to high, and yellow shading marks a protein complex. For multi-omics integration, NetComplex additionally supports two strategies: a rank-fusion representation, in which RNA and protein ranks are combined into a single restart vector; and a multilayer representation, in which RNA and protein layers sharing the same PPI topology are linked by same-gene edges. (**D**) The evaluation framework comprises matched transcriptome–proteome concordance as the primary benchmark, followed by biological validation (tumor-normal discrimination, pan-cancer organization and prognosis in held-out datasets), single-cell application (per-complex interferon response), methodological analyses (real versus size-matched random complexes and comparison of the full model with four variants: no ranking, no propagation, rewired network and shuffled ranks) and robustness analyses (alternative PPI networks and complex annotations, restart probability, added noise and cohort subsets). CPTAC, Clinical Proteomic Tumor Analysis Consortium; TCGA, The Cancer Genome Atlas; PPI, protein–protein interaction; CORUM, comprehensive resource of mammalian protein complexes.

### 3.2. NetComplex shows better concordance with matched proteomes

Because complex abundance cannot be measured across large numbers of samples, we first tested whether complex scores computed from the matched proteomic data could serve as a proxy ground truth. When each of the nine methods was also applied to the proteomic data, the transcriptomics-based method that agreed best with the proteomics-based scores depended on which method had been used to compute them (**Fig. S1**). For example, NetComplex ranked first when the proteomics-based scores were also computed with NetComplex. Proteomics-based complex scores therefore reflect the scoring procedure used to compute them and cannot serve as an unbiased proxy. Instead, we used the protein abundance profiles themselves, which do not depend on any scoring method, as an indirect benchmark: if the transcriptomics-based complex scores of a method capture protein-level variation, the relationships among samples derived from these scores should resemble those derived from the protein abundance profiles.

Using STRING as the default PPI network, we evaluated concordance between transcriptome-derived complex scores and matched proteomic profiles across ten CPTAC tumor cohorts and five feature-retention fractions. NetComplex achieved the highest overall concordance, with a mean Mantel correlation of 0.579, compared with 0.531 for both Mean and ssGSEA (**Fig. 2A**). It also achieved the highest mean symmetric Procrustes correlation (0.715), exceeding ssGSEA (0.667) and Mean (0.659). NetComplex also exceeded gene-level RNA, both with all genes (Mantel 0.507; Procrustes 0.632) and with top-CV genes matched in number (Mantel 0.415; Procrustes 0.578). At the cohort level, NetComplex ranked first in seven of ten cancer types according to Mantel correlation and in eight of ten cancer types according to symmetric Procrustes correlation (**Fig. 2B**). Per-cancer comparisons with Mean and ssGSEA are shown in **Fig. 2C, D**. In paired cohort-level tests, NetComplex achieved higher Mantel correlation than every comparator (adjusted p-value ≤ 0.0137). This result was corroborated by symmetric Procrustes correlation (adjusted p-value ≤ 0.00488).

**Figure 2.**
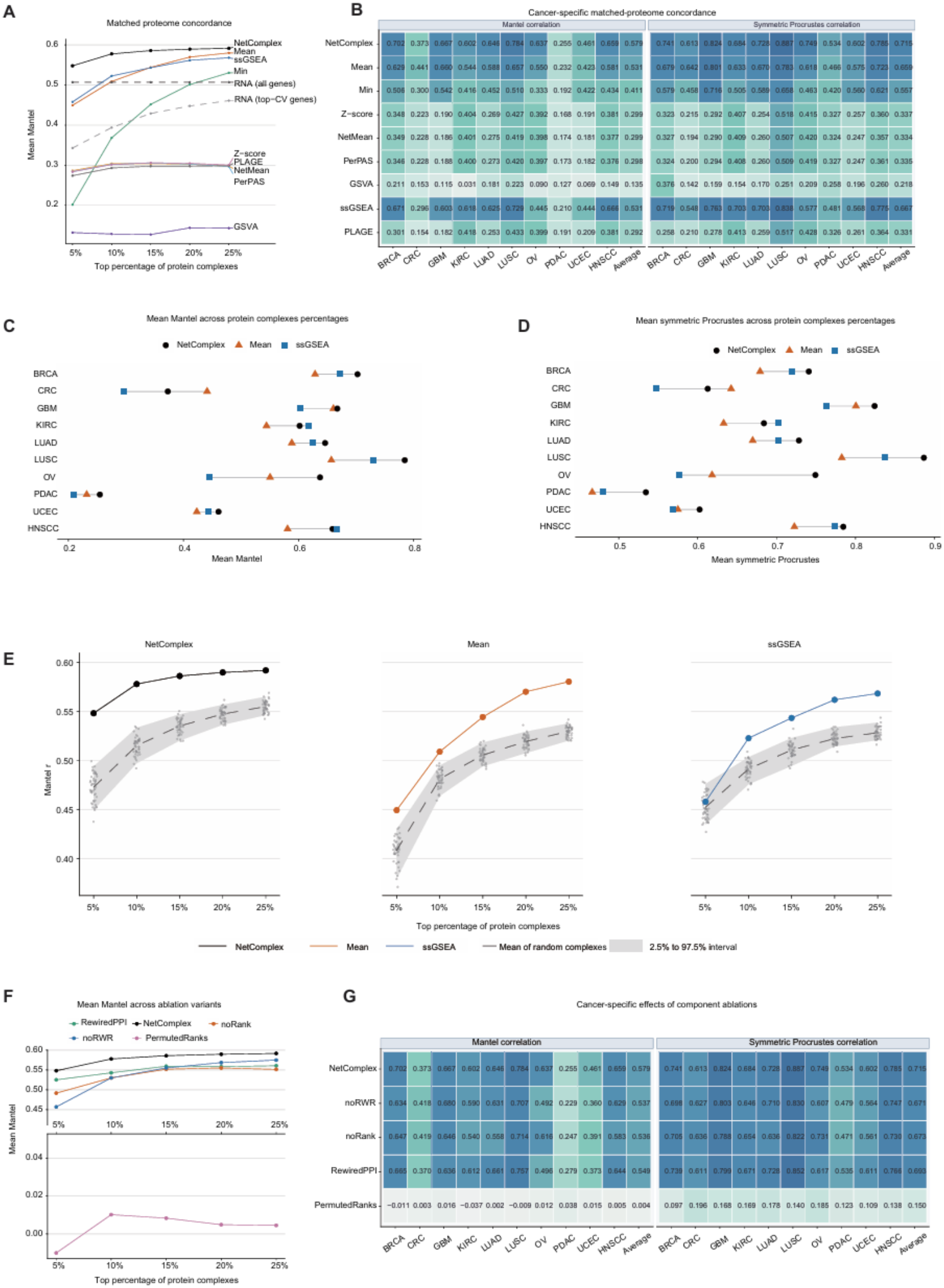
Cross-omics concordance of NetComplex with matched proteomes. (**A**) Mean Mantel correlation across CPTAC cohorts and CV-based complex-retention fractions (5–25%) for NetComplex and benchmark methods. Dashed lines show gene-level RNA references: all genes (horizontal) and top-CV genes matched in number to the retained complexes. (**B**) Cancer-level mean Mantel correlation and symmetric Procrustes correlation across retention fractions; the final column denotes the cross-cancer mean. Per-cancer comparison of NetComplex, Mean, and ssGSEA using Mantel correlation (**C**) or symmetric Procrustes correlation (**D**). (**E**) Mantel correlation with real CORUM complexes versus 50 sets of size-matched random complexes for NetComplex, Mean, and ssGSEA; the dashed line and grey band show the mean and 2.5–97.5% interval of random sets. (**F**) Effects of removing RWR (noRWR), rank normalization (noRank), real PPI topology (RewiredPPI), or rank-to-network correspondence (PermutedRanks) on mean Mantel correlation. (**G**) Cancer-level ablation results for Mantel correlation and symmetric Procrustes correlation. All analyses used STRING and CORUM.

To test whether this concordance depended on real complex membership, we compared CORUM complexes with 50 sets of size-matched random complexes. Averaged across cohorts and retention fractions, NetComplex achieved a Mantel r of 0.579 with real complexes, exceeding all random sets (random mean 0.525; **Fig. 2E**). Mean (0.531 vs. 0.489) and ssGSEA (0.531 vs. 0.501) also exceeded all random sets. Among the remaining methods, Z-score, NetMean, and PerPAS showed small gains, whereas GSVA and PLAGE did not consistently exceed random sets (**Fig. S2**). At the top 5% retention fraction, the cohort-stratified rank test supported higher concordance with real complexes for NetComplex (p-value = 0.003) and Mean (p-value = 0.022), but not for ssGSEA (p-value = 0.68) (**Fig. S3**).

All component ablations reduced cross-omics concordance (**Fig. 2F**, **G**). Mean Mantel and symmetric Procrustes correlations decreased to 0.537 and 0.671 without RWR, to 0.536 and 0.673 without rank normalization, and to 0.549 and 0.693 with degree-preserving PPI rewiring. Permuting sample-specific rank scores produced near-null Mantel correlation (0.004) and markedly reduced Procrustes correlation (0.150), indicating that concordance requires correspondence between sample-specific expression ranks and the PPI network. In paired cohort-level tests, all four ablations showed lower symmetric Procrustes correlation than the full model (adjusted p-value ≤ 0.0137); for Mantel correlation, noRWR, noRank and PermutedRanks were significantly lower (adjusted p-value = 0.0326, 0.0137 and 0.0039, respectively), whereas RewiredPPI was not (adjusted p-value = 0.0527).

### 3.3. NetComplex distinguishes tumor and normal tissues

We next evaluated whether complex-score representations separated tumor and adjacent-normal samples across 14 TCGA cohorts and five feature-retention fractions (5%, 10%, 15%, 20%, and 25%; **Supplementary Note 3**). Averaged across fractions, NetComplex achieved the highest mean AUC (0.964) and mean clustering accuracy (0.900) among the evaluated methods (**Fig. 3A-B**; **Fig. S4**; **Fig. S5**). At the most stringent setting, retaining the top 5% most variable complexes, NetComplex achieved a mean AUC of 0.973, compared with 0.913 for ssGSEA and 0.888 for GSVA. Its mean clustering accuracy was 0.907, exceeding ssGSEA (0.854), GSVA (0.846), and Mean (0.837).

**Figure 3.**
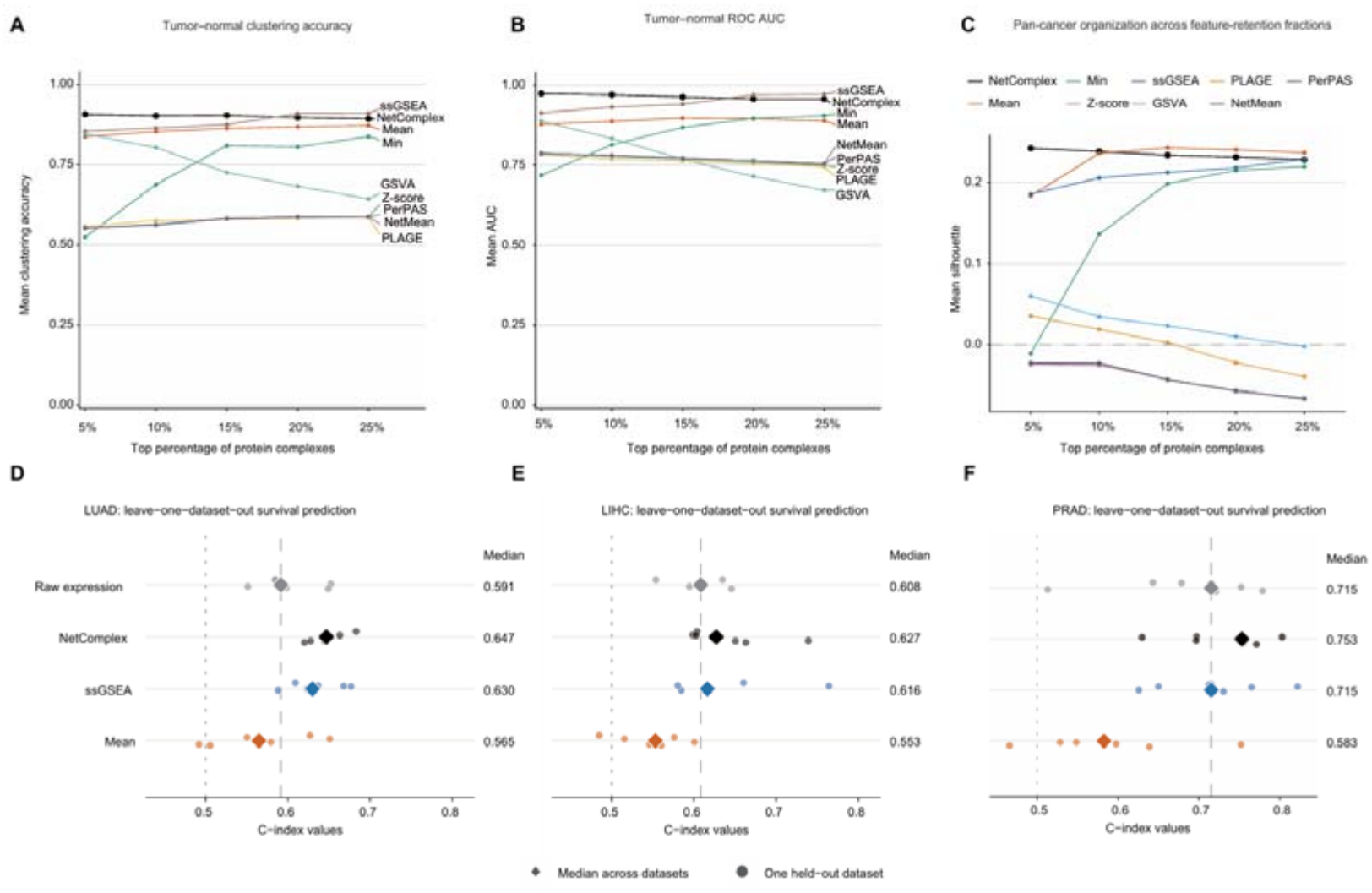
NetComplex distinguishes tumor from normal tissues, preserves pan-cancer structure, and supports survival prediction. (**A**) Mean clustering accuracy and AUC (**B**) for tumor-normal separation across 14 TCGA cancer types at five CV-based complex-retention fractions (5–25%). (**C**) Mean silhouette coefficient for pan-cancer sample structure across five CV-based complex-retention fractions in 14 TCGA tumor-only cancer types. (**D**–**F**) Leave-one-dataset-out survival prediction in lung adenocarcinoma (LUAD), hepatocellular carcinoma (LIHC), and prostate adenocarcinoma (PRAD). Each dataset was held out in turn and predicted by a Lasso-Cox model trained on the remaining datasets of the same cancer type, using raw gene expression (baseline) or NetComplex, ssGSEA, or Mean complex scores as features. Circles denote C-index values of individual held-out datasets, and diamonds denote medians across datasets (values shown on the right). The dotted line marks a C-index of 0.5, and the dashed line marks the median C-index of raw expression.

### 3.4. Pan-cancer organization and prognostic prediction

We assessed whether complex-score profiles retained cancer-type organization across 5,735 TCGA tumor samples from 14 tumor-only cancer types (**Supplementary Note 3**). At the top 5% feature-retention fraction, NetComplex achieved the highest mean silhouette coefficient (0.242), exceeding ssGSEA (0.186) and Mean (0.184) (**Fig. 3C**; **Fig. S6**).

We further evaluated the prognostic utility of complex scores in leave-one-dataset-out analyses (**Supplementary Note 3**). In LUAD, LIHC, and PRAD, NetComplex models achieved median held-out C-indices of 0.647, 0.627, and 0.753, respectively. These were higher than those of the raw gene-expression baseline (0.591, 0.608, 0.715) and of ssGSEA complex scores (0.630, 0.616, 0.715) (**Fig. 3D–F**). Across nine further cancer types, NetComplex had the highest median C-index of the four feature sets in six (BLCA, BRCA, GBM, OV, PAAD, and STAD) (**Fig. S7**).

### 3.5. Robustness across PPI networks, complex annotations, and complex sizes

To assess robustness to PPI network choice, we repeated the matched-proteome benchmark using BioGRID and HuRI (**Supplementary Note 4**). NetComplex achieved mean Mantel correlation and symmetric Procrustes correlation values of 0.566 and 0.701 with BioGRID, and 0.534 and 0.673 with HuRI, respectively (**Fig. 4A-B**; **Figs. S8 and S9**). NetComplex remained the highest-performing method under each network resource, although its margin over ssGSEA and Mean was smaller with HuRI. This attenuation reflects network coverage (**Fig. S10**): HuRI covered fewer than half of the CORUM member genes, leaving all members isolated in 24.3% of complexes (1,195 of 4,923), for which the NetComplex score reduces exactly to the mean of member ranks. On average, 53.4% of the members of a complex were isolated. The corresponding fractions were below 3% for STRING and BioGRID, which each covered over 95% of member genes.

**Figure 4.**
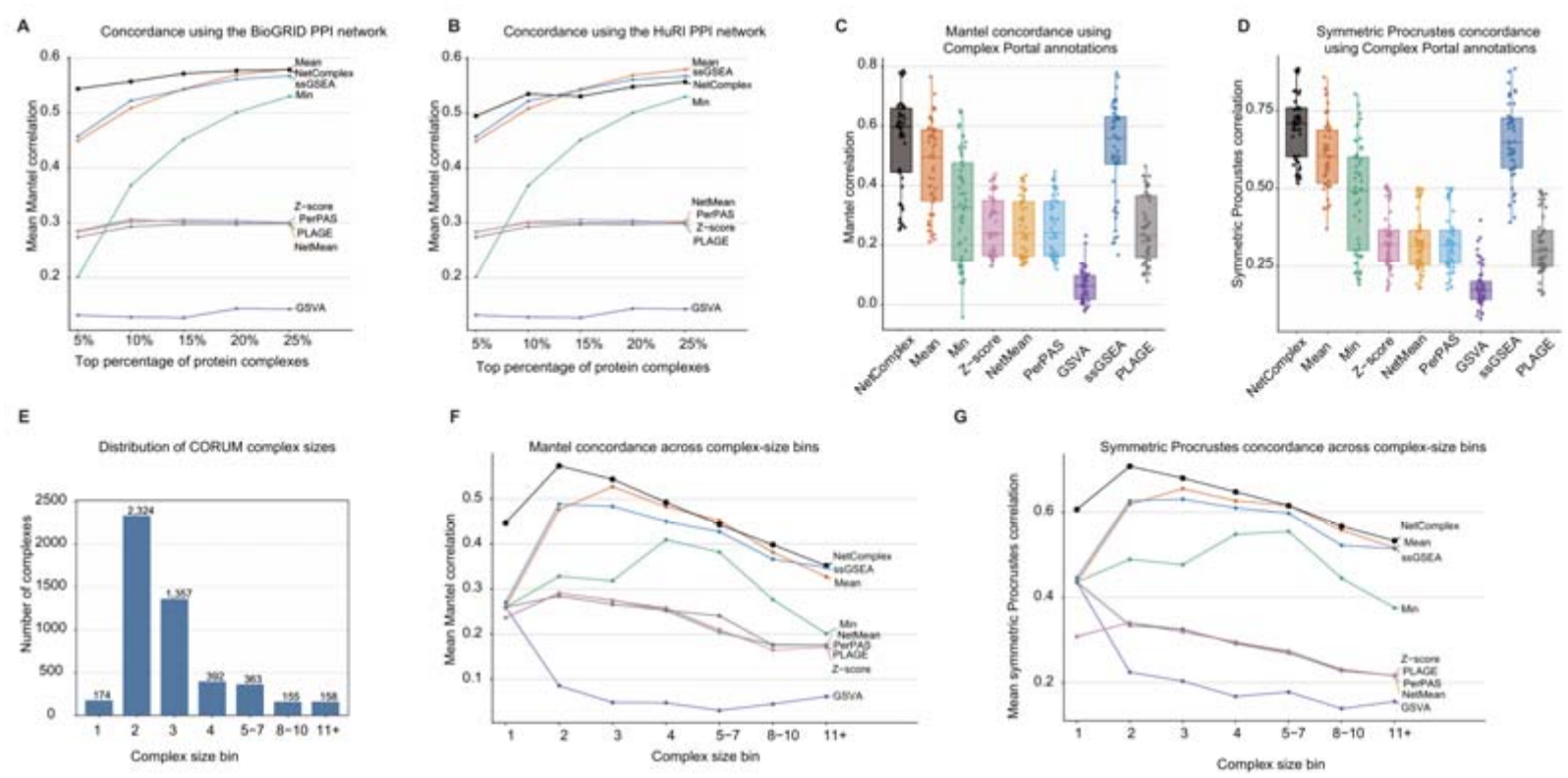
Robustness of NetComplex to PPI network choice, protein-complex annotation, and complex size. Mean Mantel correlation between transcriptome-derived complex scores and matched proteomic sample structure across ten CPTAC cohorts using the BioGRID (**A**) or HuRI (**B**) PPI network. Distributions of Mantel correlation (**C**) and symmetric Procrustes correlation (**D**) for NetComplex and benchmark methods using Complex Portal protein-complex annotations. Boxes summarize all cancer-cohort and feature-retention-fraction observations. Points denote individual observations. (**E**) Distribution of CORUM protein complexes across member-count bins used for the size-stratified analysis. Mean Mantel correlation (**F**) and symmetric Procrustes correlation (**G**) by protein-complex size bin. Values are averaged across ten CPTAC cohorts and five feature-retention fractions.

Changing the protein-complex annotation from CORUM to Complex Portal retained the main result (**Fig. 4C-D**). Across cancer cohorts and feature-retention fractions, NetComplex achieved mean Mantel correlation and symmetric Procrustes correlation values of 0.550 and 0.699, exceeding ssGSEA (0.519 and 0.652) and Mean (0.465 and 0.607).

We stratified CORUM complexes by member count (**Fig. 4E-G**). NetComplex achieved the highest mean Mantel and symmetric Procrustes correlations in six of seven size categories. Across categories, the corresponding values were 0.464 and 0.623, compared with 0.415 and 0.575 for Mean.

The result was also retained when feature selection was based on score standard deviation rather than coefficient of variation (**Fig. S11**). Across the ten CPTAC cohorts and five top-SD retention fractions, NetComplex achieved the highest mean Mantel correlation (0.568) and symmetric Procrustes correlation (0.708).

### 3.6. Parameter sensitivity analysis

We first varied the RWR restart parameter (**Fig. 5A**; **Supplementary Note 5**). Mean Mantel and symmetric Procrustes correlations were 0.524 and 0.680 at α = 0.1, increased to 0.579 and 0.715 at α = 0.3, and remained high at α = 0.5. Larger restart probabilities gradually reduced concordance (0.544 and 0.679 at α = 0.9).

**Figure 5.**
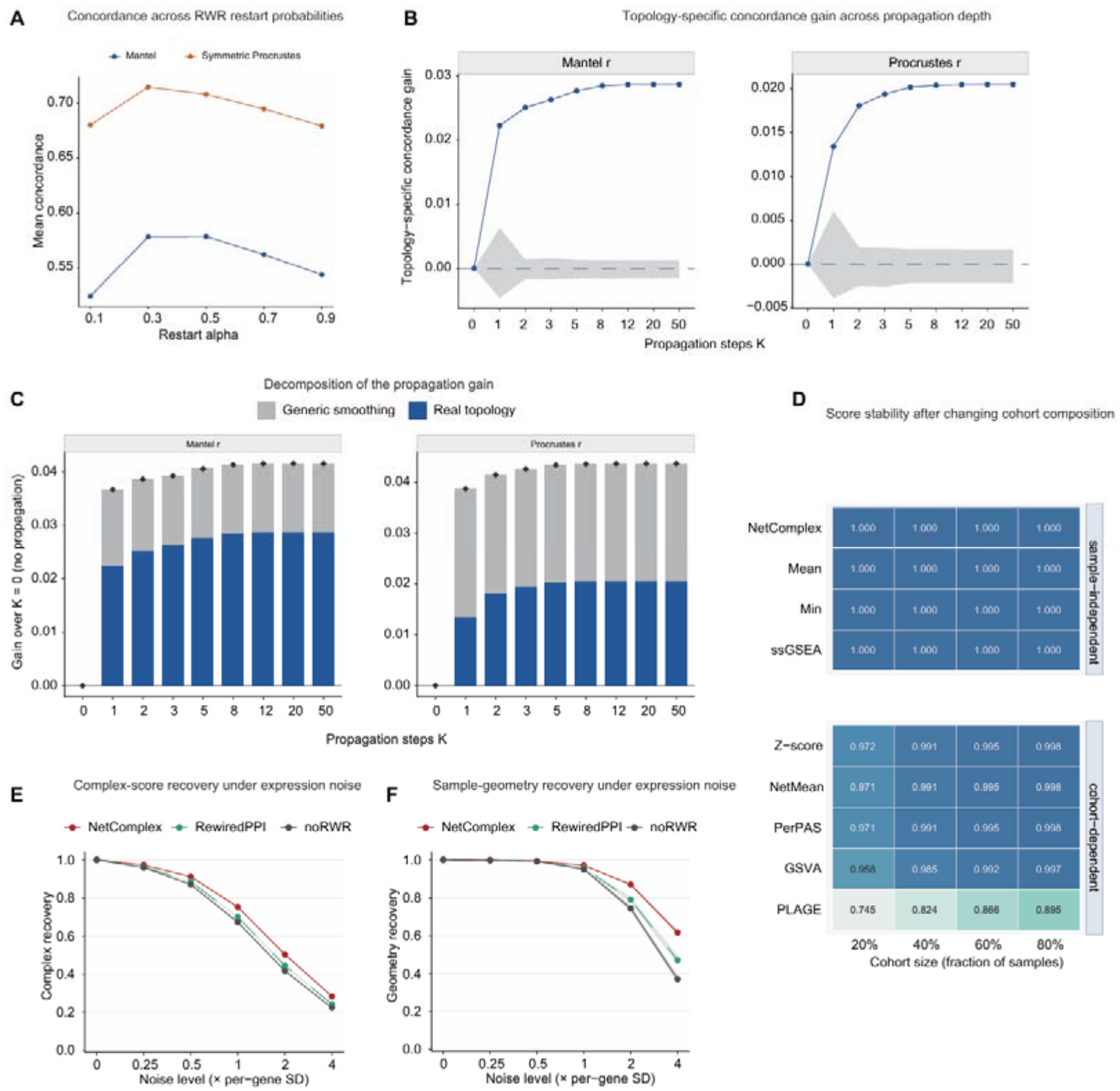
Parameter sensitivity and stability of NetComplex scores. (**A**) Cross-omics concordance across RWR restart parameters (α = 0.1–0.9) using STRING and CORUM. Values are mean Mantel correlation and symmetric Procrustes correlation across ten CPTAC cohorts after averaging the five CV-based feature-retention fractions within each cohort. (**B**) Topology-specific concordance gain across propagation steps K with α fixed at 0.3. Lines show the difference between the real STRING network and the mean of 20 degree-preserving rewired networks. Grey bands show the empirical 2.5–97.5% range of the rewired null centered at zero. (**C**) Decomposition of the total propagation gain relative to K = 0 into generic smoothing, obtained with degree-preserving rewired networks, and the additional contribution of real STRING topology. Diamonds denote the total gain. (**D**) Cohort-composition stability of complex scores in nested CPTAC-KIRC subsets. Each heatmap cell shows the Spearman correlation between scores for samples shared by a subset and the full cohort. Sample-independent and cohort-dependent methods are shown separately. (**E**–**F**) Recovery of clean complex-score representations after gene-wise Gaussian expression perturbation. Complex recovery (**E**) measures recovery of individual complex-score profiles, whereas geometry recovery (**F**) measures recovery of sample-distance structure. Lines show means across ten CPTAC cohorts. Noise levels are expressed relative to each gene’s cross-sample standard deviation.

We next assessed the effect of propagation depth on matched-proteome concordance (**Fig. 5B**). Without propagation (K = 0), mean concordance was 0.537 for Mantel correlation and 0.671 for symmetric Procrustes correlation. One propagation step increased these values to 0.574 and 0.710, respectively. The advantage of the real STRING network over degree-preserving rewired networks increased from 0.022 for Mantel correlation and 0.013 for Procrustes correlation at K = 1 to 0.029 and 0.020 at K = 20, respectively, and remained stable thereafter. Thus, most of the improvement was acquired during the first few propagation steps and was retained at the converged solution. The corresponding absolute concordance trajectories for the real STRING network, degree-preserving rewired networks, and the no-restart control are shown in **Fig. S12**.

We next separated the propagation gain into generic network smoothing and the additional contribution of real PPI topology (**Fig. 5C**). Generic smoothing was defined as the improvement obtained with degree-preserving rewired networks relative to the unpropagated K = 0 baseline, whereas the topology-specific component was the additional improvement of the real STRING network over the rewired null. At K = 50, generic smoothing contributed 0.0129 of the total 0.0416 Mantel-correlation gain, whereas real STRING topology contributed 0.0286 (68.9%). For symmetric Procrustes correlation, generic smoothing and real topology contributed 0.0232 and 0.0205, respectively, to a total gain of 0.0437. The topology-specific component therefore accounted for 46.9%. Therefore, propagation benefits reflected both generic smoothing and biologically meaningful PPI wiring beyond the degree sequence.

### 3.7. Score stability under cohort-composition and expression-noise perturbations

We assessed whether complex scores assigned to a sample changed when unrelated samples were added to or removed from the analyzed cohort (**Fig. 5D**; **Supplementary Note 6**). In nested subsets of the KIRC cohort, NetComplex scores for samples shared with the full cohort were identical at every subset fraction examined: Spearman correlation was 1.000 and mean absolute error was 0 for the 20%, 40%, 60%, and 80% subsets.

We next examined robustness to gene-level Gaussian expression noise (**Fig. 5E-F**). At a noise level equal to one gene-wise cross-sample standard deviation, NetComplex retained a complex-score recovery of 0.753 and a sample-geometry recovery of 0.971. Both values exceeded those obtained with the degree-preserving RewiredPPI control (0.700 and 0.957) and the no-RWR model (0.673 and 0.950). At the highest noise level, NetComplex also retained greater complex-score recovery (0.285) and geometry recovery (0.618) than the rewired-PPI (0.243 and 0.472) and no-RWR (0.224 and 0.372) controls. These results indicate that propagation improves resistance to expression noise and that part of this benefit depends on the biological topology of the PPI network.

### 3.8. NetComplex extends to single-cell data

We evaluated NetComplex in two interferon-stimulation single-cell datasets using 27 stimulus-responsive complexes and 20 housekeeping complexes as negative controls (**Fig. 6A-D**). In GSE96583, NetComplex achieved a mean AUC of 0.828 for stimulus-responsive complexes, compared with 0.425 for negative-control complexes. Its mean AUC for the stimulus-responsive complexes exceeded those of ssGSEA (0.680), UCell (0.611), and AUCell (0.607). In GSE226572, NetComplex again achieved a mean AUC of 0.775 for stimulus-responsive complexes, compared with 0.524 for negative-control complexes. Ablation results were directionally consistent with contributions from propagation and PPI topology. Relative to full NetComplex, mean AUC for stimulus-responsive complexes decreased from 0.828 to 0.596 without RWR and to 0.460 with a degree-preserving rewired PPI in GSE96583. The corresponding values in GSE226572 were 0.775, 0.662, and 0.650, respectively.

**Figure 6.**
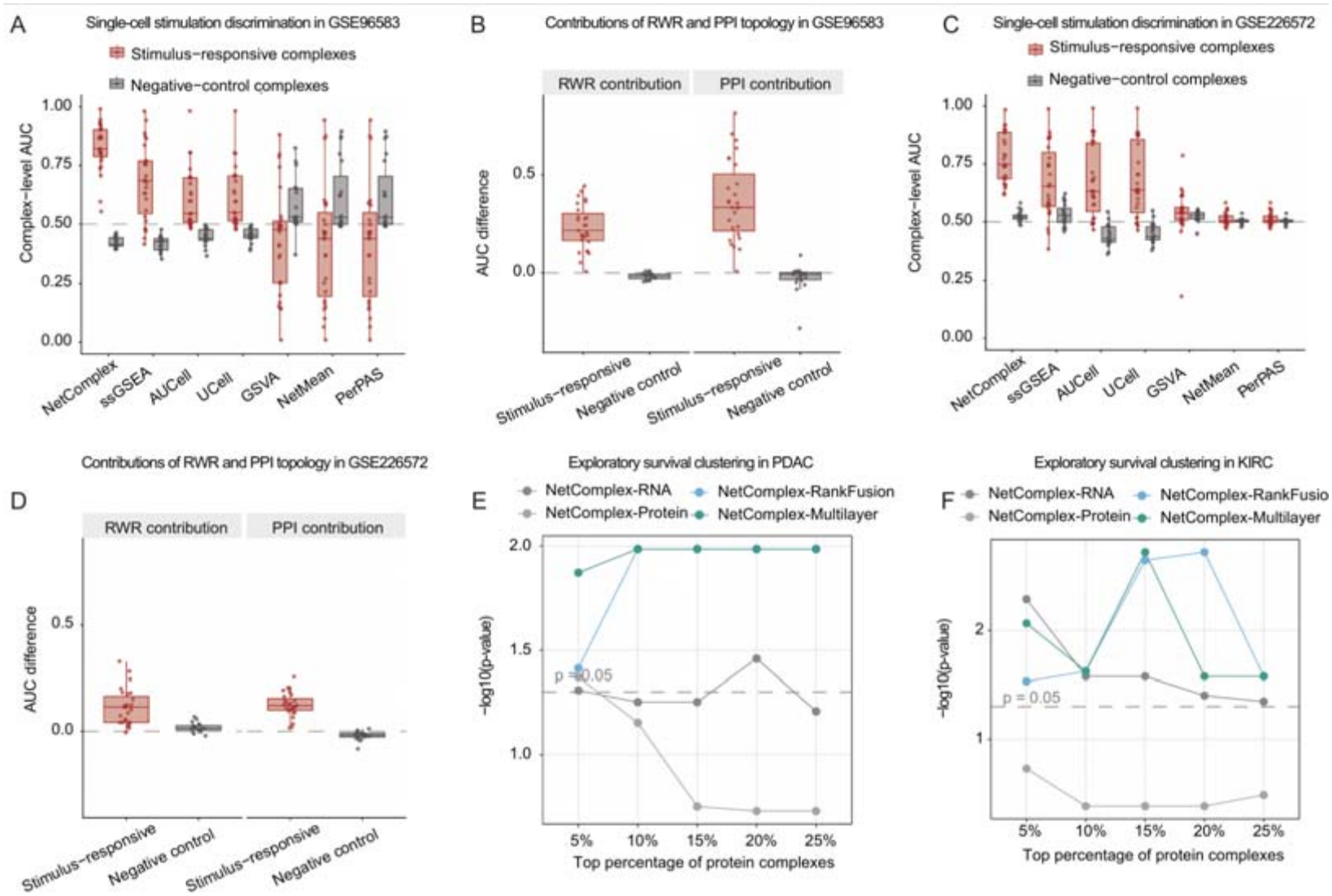
NetComplex extends to single-cell stimulation data and matched RNA–proteome survival analyses. Complex-level AUC distributions for curated stimulus-responsive complexes and housekeeping negative-control complexes in GSE96583 (**A**) and GSE226572 (**C**). AUC quantifies separation of stimulated and control cells. Each point represents one complex, and boxes show medians and interquartile ranges. Per-complex effects of RWR and PPI topology in GSE96583 (**B**) and GSE226572 (**D**). Values are the AUC difference between NetComplex and either noRWR or RewiredPPI. Positive values favor the full model. RewiredPPI denotes propagation on a degree-preserving rewired STRING network. Survival-cluster analyses in matched CPTAC-PDAC (**E**) and CPTAC-KIRC (F) cohorts. For each RNA-only, protein-only, rank-fusion multi-omics, or multilayer NetComplex representation, the top 5–25% most variable complexes were used for k-means clustering (k = 2).

### 3.9. Multi-omics extension, survival evaluation and computational efficiency

Rank-fusion and multilayer NetComplex representations achieved nominal survival separation across all five feature-retention fractions in PDAC and KIRC (**Fig. 6E–F**; **Fig. S13**; **Supplementary Note 7**). Both representations yielded lower minimum log-rank P values than RNA-only scores in KIRC (0.00189 vs. 0.00514) and PDAC (0.01033 vs. 0.03466). No representation achieved nominal significance in GBM, LUAD, or LUSC.

Across simulated bulk and single-cell datasets, NetComplex runtime scaled approximately linearly with sample or cell number, requiring 6.4 s for 500 bulk samples and 124.6 s for 10,000 cells with 1,000 complexes (**Fig. S14**).

### 3.10. Case studies: complex-level signals missed by member-based scoring

In TCGA-KIRC, we selected the WRN–XRCC5–XRCC6 complex as a representative case (**Fig. 7A-B**). Its paired tumor-normal NetComplex effect was large (standardized paired effect size 1.09; adjusted p-value 5.4e^−13^), whereas the member-mean score was weak (effect size 0.11; adjusted p-value 0.39). WRN and XRCC5 showed no significant paired expression change, and only XRCC6 was significant (**Fig. S15**). Most of the increase came from the network neighbors of WRN, XRCC5 and XRCC6, genes outside the complex whose higher tumor expression was propagated to the three subunits (**Fig. 7B**).

**Figure 7.**
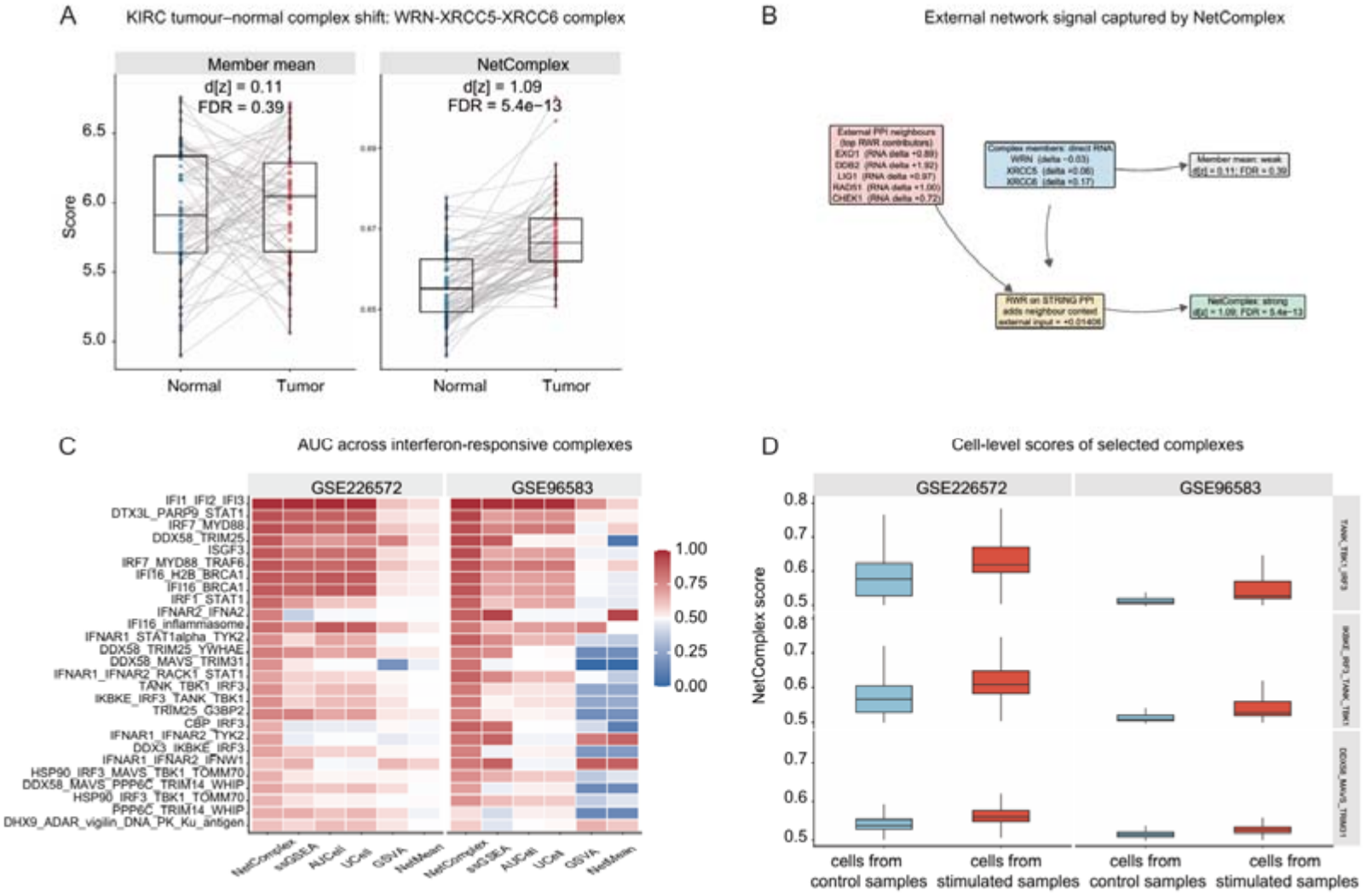
NetComplex reveals complex-level signals missed by member-based scoring. (**A**) In paired TCGA-KIRC tumor-normal samples, the WRN–XRCC5–XRCC6 complex shows a strong NetComplex shift but a weak member-mean shift. Lines connect matched samples; boxes show medians and interquartile ranges. *d*[*z*] denotes the standardised paired tumor-normal effect size, and FDR indicates the BH-adjusted p-value. (B) Schematic decomposition of the KIRC case, showing weak direct member expression but positive input from connected external PPI neighbors propagated through the network. (C) Per-complex AUCs for NetComplex and conventional single-cell scoring methods across interferon-responsive complexes in GSE226572 and GSE96583. (**D**) Cell-level NetComplex-score distributions for the three selected complexes in cells from control and stimulated samples.

In the single-cell interferon-response analysis, NetComplex identified three complexes in GSE96583 that were weakly detected by conventional methods: DDX58–MAVS–TRIM31, IKBKE–IRF3–TANK–TBK1, and TANK–TBK1–IRF3 (**Fig. 7C**). NetComplex AUC values ranged from 0.80 to 0.82, whereas the best comparator AUCs ranged from 0.50 to 0.56. In GSE226572, NetComplex remained higher than the best comparator for all three complexes. Their cell-level NetComplex-score distributions are shown in **Fig. 7D**. Direct member detection in GSE96583 was low (**Fig. S16**), while network partners accounted for 58%–91% of the positive score change, supporting the interpretation that network context recovered complex-level interferon signals not evident from member expression alone.

## 4. Discussion

NetComplex introduces a network-propagation-based strategy for sample-specific protein-complex scoring from bulk transcriptomic, single-cell, and multi-omics data. In the primary benchmark, transcriptome-derived NetComplex scores reproduced the sample structure of matched proteomes more faithfully than all eight comparator methods in cohort-level paired tests. The same representation achieved the highest tumor-normal discrimination, preserved pan-cancer organization, and supported prognostic modeling. These results support the central premise of this work: representing a protein complex as a network-embedded, sample-specific entity rather than an unordered gene list recovers protein-level structure that conventional gene-set statistics applied to the same annotations do not capture.

Per-gene mRNA and protein abundances correlate only moderately, because translation efficiency, protein turnover and, in particular for complexes, the preferential degradation of unassembled subunits decouple the two layers (23). Protein abundance for a complex member therefore reflects not only its own transcript level but also the availability of its physical partners (24). By propagating expression over the PPI network, NetComplex scores each subunit using both its own expression and that of its interaction partners. This may partly capture whether a subunit’s partners are available for assembly, and hence whether it is stable at the protein level. Our ablation analyses indicate that this gain is not merely an artifact of smoothing. Removing RWR or rank normalization reduced concordance. STRING topology accounted for 68.9% of the total Mantel gain and 46.9% of the Procrustes gain, with generic smoothing accounting for the remainder. The relatively high concordance of random complexes (Mantel r = 0.525) likely reflects their use of genuine expression data rather than randomized expression values. Because network propagation occurs before complex aggregation, even randomly grouped genes retain sample-specific information and can collectively capture global variation shared between transcriptomic and proteomic profiles. Nevertheless, real CORUM complexes achieved higher concordance (Mantel r = 0.579), with NetComplex showing the largest real-versus-random improvement among the three top-performing methods. This suggests that curated complex membership provides additional information beyond the global sample structure captured by random gene combinations.

NetComplex remained the top-performing method across STRING, BioGRID and HuRI, with both CORUM and Complex Portal annotations, and in six of seven complex-size strata. The largest gains were observed for singleton and two-subunit complexes, which together account for 50.7% of CORUM complexes. For small complexes, conventional gene-set methods have limited within-set information to exploit, whereas network propagation incorporates signals from interaction partners outside the annotated set. NetComplex is therefore particularly useful for small complexes, which constitute the majority of curated CORUM complexes.

Three further properties are relevant to practical use. First, NetComplex scores are independent of cohort composition. Second, network propagation improves tolerance to expression noise, partly through biologically meaningful PPI topology. This may also explain the favorable performance of NetComplex in sparse single-cell data, where interaction partners compensate for undetected subunits. Third, NetComplex is computationally efficient, scoring 10,000 cells in about 2 min. To facilitate practical use, NetComplex is available as an installable Python package.

Several limitations should be considered. First, no large-scale reference dataset currently provides sample-resolved abundance or assembly states for human protein complexes. Accordingly, our primary benchmark assessed recovery of independently measured matched-proteome sample organization rather than direct complex abundance or assembly. Second, in transcriptomics-only data, NetComplex provides a network-informed, expression-derived complex score and does not model subunit stoichiometry, post-translational modification, subcellular localization, or physical assembly. Third, performance depends on the coverage and biological relevance of the reference PPI network, which remains incomplete and does not capture tissue-, condition-, or isoform-specific interactions. Finally, the single-cell and survival analyses were based on retrospective public datasets. Prospective validation and direct comparison with complex-resolved proteomic assays, when available, will be important future directions.

In summary, NetComplex provides a network-informed, biologically interpretable framework for protein-complex-level analysis of transcriptomic, single-cell and multi-omic profiles. By making the interaction context of subunits explicit, it offers a route to detecting coordinated, complex-level signals that are difficult to resolve at the level of individual genes.

## Supplementary Figures

**Figure S1. Per-complex RNA–protein correlation across nine scoring methods.** Complex scores were computed with each of nine methods from mRNA (rows) and from protein abundance (columns) in 10 CPTAC cohorts. Cell values are Spearman correlations across samples, averaged over complexes within each cohort and then over cohorts.

**Figure S2. Concordance with the proteome for real CORUM and random complexes, for six further methods.** Each random complex has the same size as a CORUM complex, with members drawn from genes outside CORUM (50 random sets). Mantel r compares sample layouts from complex scores with those from the proteome at each top-CV fraction of complexes, averaged over 10 CPTAC cohorts. Colored line, real CORUM; grey points, random sets; dashed line, mean of random sets; grey band, 2.5th–97.5th percentiles.

**Figure S3. Real CORUM versus size-matched random complexes at the top 5% CV fraction.** Mantel correlation with matched proteomes in ten CPTAC cohorts for each scoring method. Grey, 50 random complex sets (one point per cohort per set); orange, real CORUM complexes (one point per cohort). P values, two-sided cohort-stratified rank test.

**Figure S4. Cancer-specific tumor-normal discrimination across feature-retention fractions.** Heatmaps show mean AUC and clustering accuracy for each method in 14 TCGA cancer types. Values are averaged across the 5%, 10%, 15%, 20%, and 25% CV-based complex-retention fractions; the final column shows the mean across cancer types.

**Figure S5. Per-cancer tumor-normal discrimination at the top 5% feature-retention fraction.** NetComplex, Mean, and ssGSEA are compared using clustering accuracy (left) and AUC (right) across 14 TCGA cancer types. Points denote methods, and grey segments span the three methods within each cancer type.

**Figure S6. Cancer-specific pan-cancer structure preservation.** Heatmap cells show mean silhouette coefficients for each method across 14 TCGA tumor-only cancer types, averaged over the five CV-based complex-retention fractions. The final column shows the mean across cancer types.

**Figure S7. Leave-one-dataset-out survival prediction in nine additional cancer types.** For each cancer type (BLCA, BRCA, CHOL, CRC, GBM, KIRC, OV, PAAD and STAD), each dataset was held out in turn, and a survival model was trained on the remaining datasets of the same cancer type. Four feature sets were compared: gene expression (Raw expression, baseline) and complex scores from NetComplex, ssGSEA and Mean. Circles, C-index of one held-out dataset; diamonds, median across datasets (value shown on the right of each panel). Dotted line, C-index = 0.5; dashed line, median C-index of Raw expression. Endpoint: overall survival, except BRCA (event-free survival).

**Figure S8. Cancer-level cross-omics concordance using the BioGRID PPI network.** Heatmaps show mean Mantel correlation and symmetric Procrustes correlation for NetComplex and benchmark methods in ten CPTAC cohorts.

**Figure S9. Cancer-level cross-omics concordance using the HuRI PPI network.** Heatmaps show mean Mantel correlation and symmetric Procrustes correlation for NetComplex and benchmark methods in ten CPTAC cohorts.

**Figure S10. PPI network coverage of CORUM complex members.** Fraction of CORUM complexes in which every member gene is an isolated node (left; *n* = 4,923) and mean fraction of isolated members per complex (right), for the three PPI networks. Isolated nodes retain their rank-normalized scores during propagation, so a complex with all members isolated is scored as the mean of its member ranks.

**Figure S11. Matched-proteome concordance across top-SD feature-retention fractions.** Mean Mantel correlation between three-component PCA distances derived from complex scores and matched proteomic profiles across ten CPTAC cancer cohorts. For each method, complexes were ranked by the across-sample standard deviation of their original signed scores, and the top 5%–25% were retained before PCA. Points indicate the mean Mantel correlation across cancer cohorts; NetComplex is shown in black.

**Figure S12. Requirement for restart during propagation.** Absolute Mantel correlation and symmetric Procrustes correlation across propagation steps K are shown for NetComplex on the real STRING network, the mean of 20 degree-preserving rewired networks, and a no-restart control (α = 0). Values are pooled across ten CPTAC cohorts after averaging the CV-based feature-retention fractions. Error bars for the rewired null denote standard deviations across rewired networks.

**Figure S13. Survival-cluster analyses in the remaining matched CPTAC cohorts.** Nominal log-rank P values for k-means survival clusters (k = 2) derived from RNA-only, protein-only, rank-fusion multi-omics, and multilayer NetComplex representations in GBM, LUAD, and LUSC. For each method, the top 5%, 10%, 15%, 20%, or 25% most variable complexes were selected independently. Lines show −log10(P-value); the dashed line indicates P = 0.05. P values are unadjusted.

**Figure S14. Runtime scaling of NetComplex and comparator methods on simulated expression data.** (A) Bulk sample-size scaling with 1,000 protein complexes fixed. (B) Bulk complex-count scaling with 100 samples fixed. (C) Single-cell count scaling with 1,000 protein complexes fixed. (D) Single-cell complex-count scaling with 2,000 cells fixed. All analyses used the STRING PPI network. Points and lines show the median wall-clock runtime across three independent runs; shaded bands indicate the interquartile range. Runtime includes complex-definition parsing and score calculation but excludes file input/output. Both axes are logarithmically scaled.

**Figure S15. Supporting results for the TCGA-KIRC WRN–XRCC5–XRCC6 case.** Paired tumor-normal RNA expression of the three complex members in TCGA-KIRC matched pairs. Lines connect samples from the same patient; boxes show medians and interquartile ranges. *d*[*z*] denotes the standardized paired tumor-normal effect size, and FDR indicates the BH-adjusted P value.

**Figure S16. Direct detection of members in selected single-cell complexes.** Detection fractions of individual complex members in cells from control and stimulated samples in GSE96583 and GSE226572. Rows denote selected complexes, columns denote datasets, colours denote member genes, and lines connect control and stimulated detection fractions for the same member. Detection fraction is the proportion of cells with non-zero expression of the corresponding gene.

## Data Availability

All data used in this study are publicly available. Expression data were obtained from CPTAC, TCGA, GEO, ArrayExpress, cBioPortal, CGGA and HCCDB. Protein complex (CORUM, Complex Portal) and PPI (STRING, BioGRID, HuRI) resources are cited in Methods.

## Code Availability

NetComplex is available on PyPI (https://pypi.org/project/netcomplex/; pip install netcomplex). Analysis code is at https://github.com/bioUroZC/NetComplex-analysis.

## Author Contributions

Zihao Chen and Dmitrij Frishman conceived and designed the study. Zihao Chen developed the NetComplex framework and Python package, curated and processed the data, performed the analyses, and prepared the figures. Zihao Chen, Zhifeng Wang, and Dmitrij Frishman wrote and revised the manuscript. Dmitrij Frishman supervised the study. All authors reviewed, revised, and approved the final manuscript.

## Acknowledgements

ChatGPT (GPT-5.6, OpenAI) was used to assist with code development and language editing, and Claude Opus 5.5 (Anthropic) was used for language editing. All code was tested and verified by the authors, who reviewed and revised all AI-assisted output and take full responsibility for the content. The tools were not used for study design, interpretation, or drawing conclusions.

## Author Biographies

**Zihao Chen** is a PhD candidate in the Department of Bioinformatics, School of Life Sciences, Technical University of Munich. His research focuses on network-based integration of transcriptomic and proteomic data in cancer.

**Zhifeng Wang** is a urologist in the Department of Urology, Henan Provincial People’s Hospital, Zhengzhou University People’s Hospital. His research interests include urological oncology and translational cancer research.

**Dmitrij Frishman** is Professor of Bioinformatics at the Technical University of Munich. His group develops computational methods for analyzing protein structure, protein interactions and genome function.

