## Supplementary figures and images for "NetComplex: estimating protein complex expression across transcriptomic and proteomic data"

### Figure S1

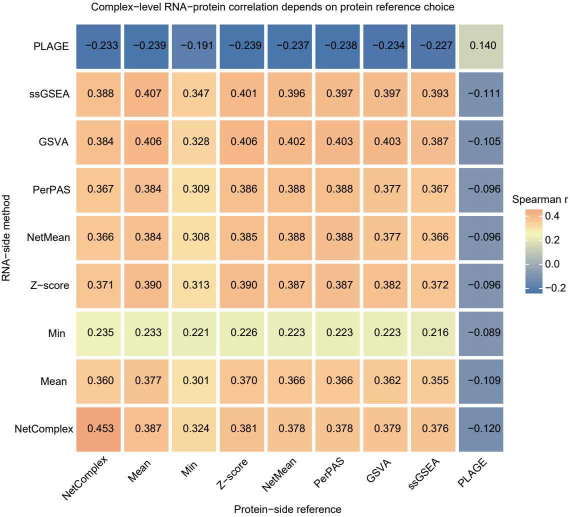

Complex−level RNA−protein correlation depends on protein reference choice
RNA−side method
PLAGE −0.233 −0.239 −0.191 −0.239 −0.237 −0.238 −0.234 −0.227 0.140
ssGSEA 0.388 0.407 0.347 0.401 0.396 0.397 0.397 0.393 −0.111
GSVA 0.384 0.406 0.328 0.406 0.402 0.403 0.403 0.387 −0.105
PerPAS 0.367 0.384 0.309 0.386 0.388 0.388 0.377 0.367 −0.096
NetMean 0.366 0.384 0.308 0.385 0.388 0.388 0.377 0.366 −0.096
Z−score 0.371 0.390 0.313 0.390 0.387 0.387 0.382 0.372 −0.096
Min 0.235 0.233 0.221 0.226 0.223 0.223 0.223 0.216 −0.089
Mean 0.360 0.377 0.301 0.370 0.366 0.366 0.362 0.355 −0.109
NetComplex 0.453 0.387 0.324 0.381 0.378 0.378 0.379 0.376 −0.120
NetComplex Mean Min Z−score NetMean PerPAS GSVA ssGSEA PLAGE
Protein−side reference
Spearman r
0.4
0.2
0.0
−0.2

### Figure S2

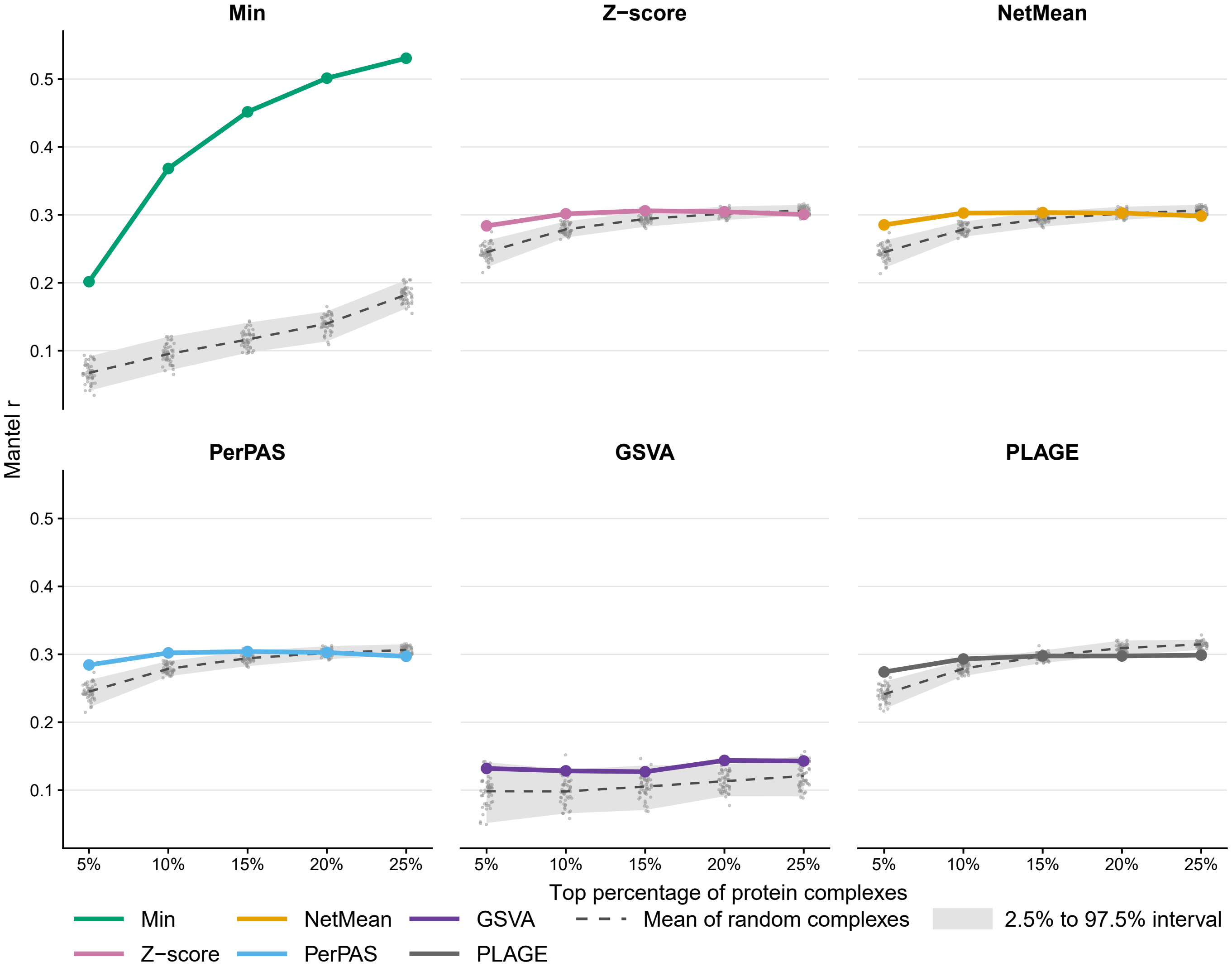

Mantel r
Min
0.5
0.4
0.3
0.2
0.1
Z−score
NetMean
PerPAS
0.5
0.4
0.3
0.2
0.1
5% 10% 15% 20% 25%
GSVA
5% 10% 15% 20% 25%
PLAGE
5% 10% 15% 20% 25%
Top percentage of protein complexes
Min
Z−score
NetMean
PerPAS
GSVA
PLAGE
Mean of random complexes
2.5% to 97.5% interval

### Figure S3

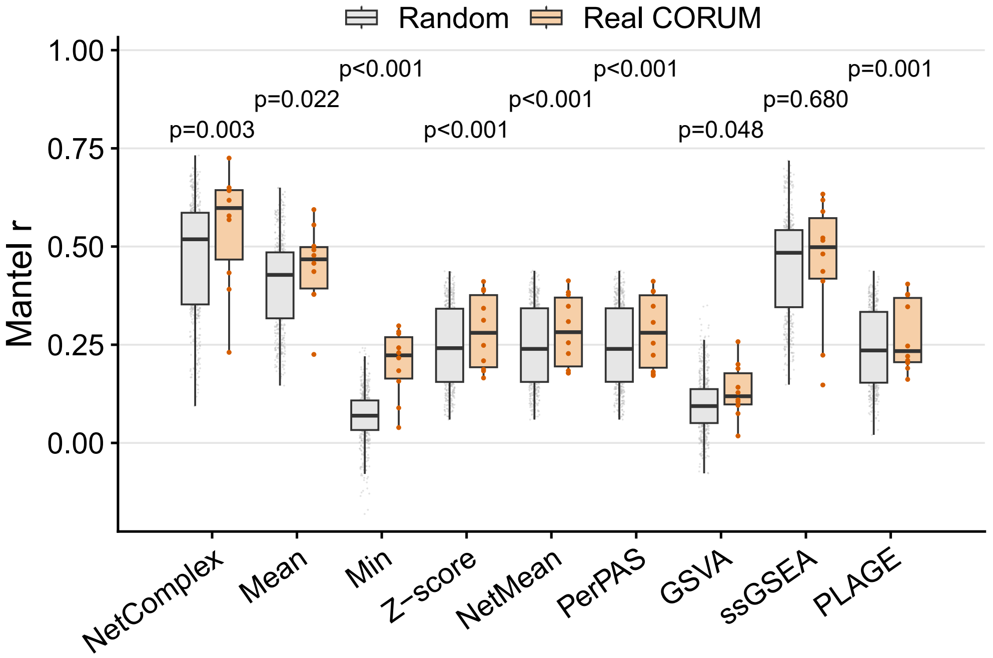

Random
Real CORUM
Mantel r
1.00
0.75
0.50
0.25
0.00
p=0.003
p=0.022
p<0.001
p<0.001
p<0.001
p<0.001
p=0.048
p=0.680
p=0.001
NetComplex
Mean
Min
Z−score
NetMean
PerPAS
GSVA
ssGSEA
PLAGE

### Figure S4

#### Cancer−level tumor−normal discrimination across CV thresholds

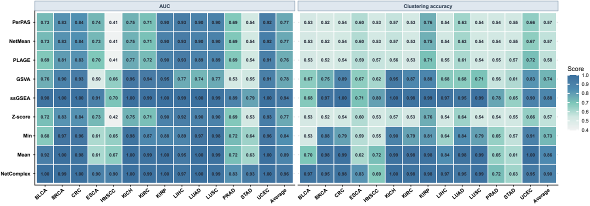

### Figure S5

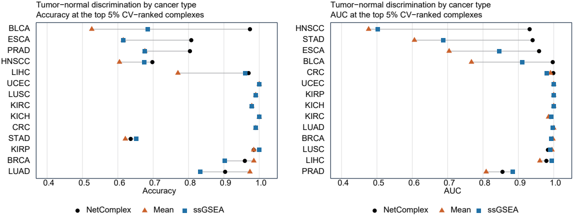

Tumor−normal discrimination by cancer type
Accuracy at the top 5% CV−ranked complexes
BLCA
ESCA
PRAD
HNSCC
LIHC
UCEC
LUSC
KIRC
KICH
CRC
STAD
KIRP
BRCA
LUAD
0.4 0.5 0.6 0.7 0.8 0.9 1.0
Accuracy
NetComplex
Mean
ssGSEA
Tumor−normal discrimination by cancer type
AUC at the top 5% CV−ranked complexes
HNSCC
STAD
ESCA
BLCA
CRC
UCEC
KIRP
KICH
KIRC
LUAD
BRCA
LUSC
LIHC
PRAD
0.4 0.5 0.6 0.7 0.8 0.9 1.0
AUC
NetComplex
Mean
ssGSEA

### Figure S6

Cancer−specific structure preservation

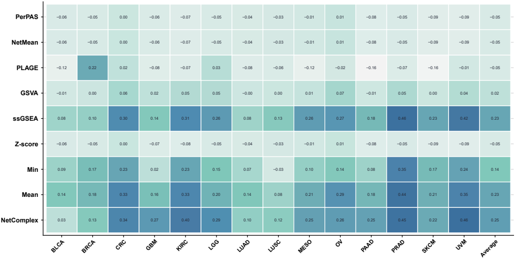

### Figure S7

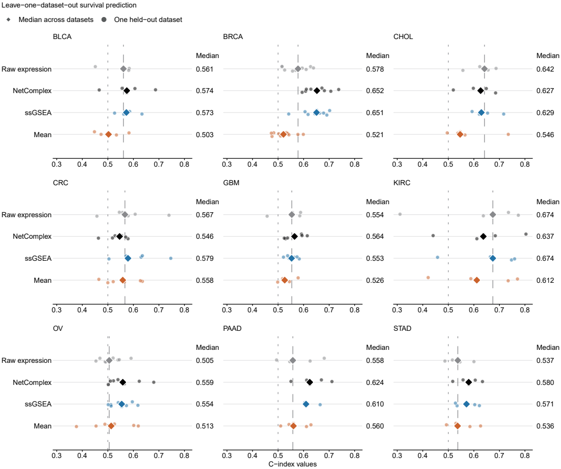

Leave−one−dataset−out survival prediction
Median across datasets
One held−out dataset
BLCA
Median
Raw expression 0.561
NetComplex 0.574
ssGSEA 0.573
Mean 0.503
0.3 0.4 0.5 0.6 0.7 0.8
BRCA
Median
0.578
0.652
0.651
0.521
0.3 0.4 0.5 0.6 0.7 0.8
CHOL
Median
0.642
0.627
0.629
0.546
0.3 0.4 0.5 0.6 0.7 0.8
CRC
Median
Raw expression 0.567
NetComplex 0.546
ssGSEA 0.579
Mean 0.558
0.3 0.4 0.5 0.6 0.7 0.8
GBM
Median
0.554
0.564
0.553
0.526
0.3 0.4 0.5 0.6 0.7 0.8
KIRC
Median
0.674
0.637
0.674
0.612
0.3 0.4 0.5 0.6 0.7 0.8
OV
Median
Raw expression 0.505
NetComplex 0.559
ssGSEA 0.554
Mean 0.513
0.3 0.4 0.5 0.6 0.7 0.8
PAAD
Median
0.558
0.624
0.610
0.560
0.3 0.4 0.5 0.6 0.7 0.8
STAD
Median
0.537
0.580
0.571
0.536
0.3 0.4 0.5 0.6 0.7 0.8
C−index values

### Figure S8

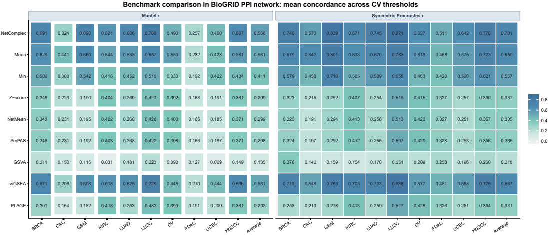

Benchmark comparison in BioGRID PPI network: mean concordance across CV thresholds
Mantel r
NetComplex 0.691 0.324 0.698 0.621 0.686 0.768 0.490 0.257 0.460 0.667 0.566
Mean 0.629 0.441 0.660 0.544 0.588 0.657 0.550 0.232 0.423 0.581 0.531
Min 0.506 0.300 0.542 0.416 0.452 0.510 0.333 0.192 0.422 0.434 0.411
Z−score 0.348 0.223 0.190 0.404 0.269 0.427 0.392 0.168 0.191 0.381 0.299
NetMean 0.343 0.231 0.195 0.402 0.268 0.428 0.400 0.165 0.185 0.371 0.299
PerPAS 0.346 0.231 0.192 0.403 0.268 0.422 0.398 0.166 0.187 0.371 0.298
GSVA 0.211 0.153 0.115 0.031 0.181 0.223 0.090 0.127 0.069 0.149 0.135
ssGSEA 0.671 0.296 0.603 0.618 0.625 0.729 0.445 0.210 0.444 0.666 0.531
PLAGE 0.301 0.154 0.182 0.418 0.253 0.433 0.399 0.191 0.209 0.381 0.292
BRCA CRC GBM KIRC LUAD LUSC OV PDAC UCEC HNSCC Average
Symmetric Procrustes r
0.746 0.570 0.839 0.671 0.745 0.871 0.637 0.511 0.642 0.778 0.701
0.679 0.642 0.801 0.633 0.670 0.783 0.618 0.466 0.575 0.723 0.659
0.579 0.458 0.716 0.505 0.589 0.658 0.463 0.420 0.560 0.621 0.557
0.323 0.215 0.292 0.407 0.254 0.518 0.415 0.327 0.257 0.360 0.337
0.323 0.191 0.294 0.413 0.256 0.513 0.422 0.327 0.251 0.357 0.335
0.324 0.197 0.292 0.412 0.256 0.507 0.420 0.328 0.253 0.356 0.335
0.376 0.142 0.159 0.154 0.170 0.251 0.209 0.258 0.196 0.260 0.218
0.719 0.548 0.763 0.703 0.703 0.838 0.577 0.481 0.568 0.775 0.667
0.258 0.210 0.278 0.413 0.259 0.517 0.428 0.326 0.261 0.364 0.331
BRCA CRC GBM KIRC LUAD LUSC OV PDAC UCEC HNSCC Average
0.8
0.6
0.4
0.2
0.0

### Figure S10

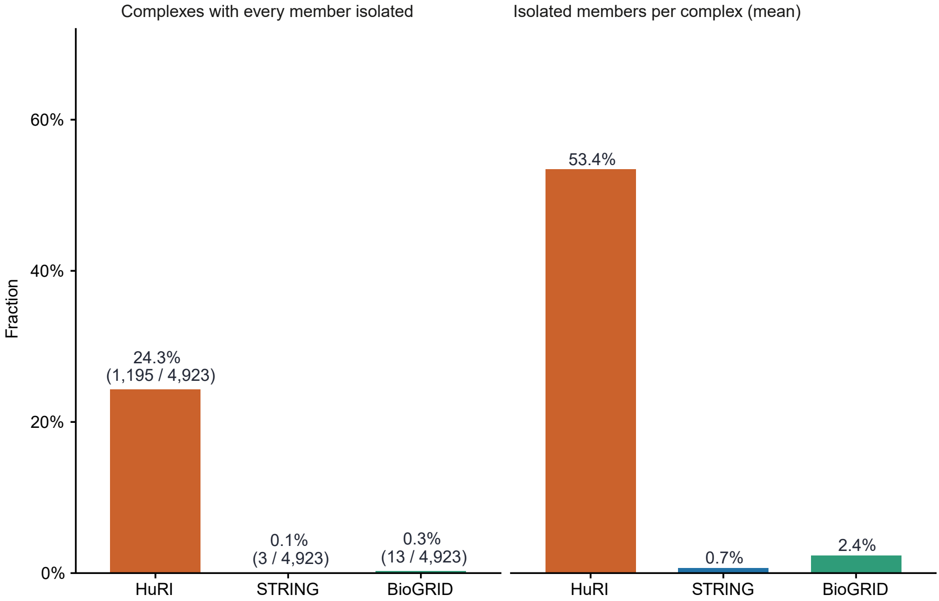

Complexes with every member isolated
Isolated members per complex (mean)
Fraction
60%
40%
20%
0%
24.3%
(1,195 / 4,923)
0.1%
(3 / 4,923)
0.3%
(13 / 4,923)
HuRI
STRING
BioGRID
53.4%
0.7%
2.4%
HuRI
STRING
BioGRID

### Figure S11

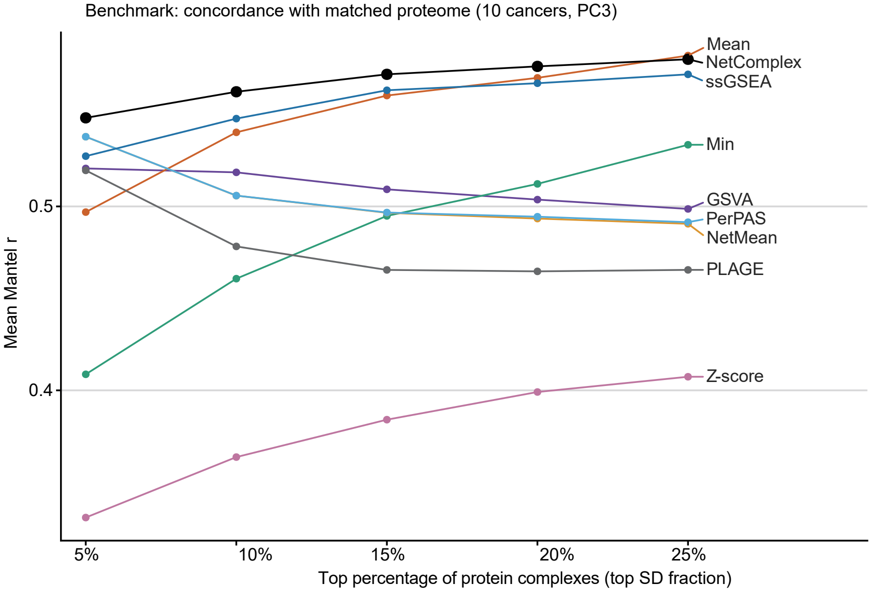

Benchmark: concordance with matched proteome (10 cancers, PC3)
Mean Mantel r
0.5
0.4
Mean
NetComplex
ssGSEA
Min
GSVA
PerPAS
NetMean
PLAGE
Z-score
5%
10%
15%
20%
25%
Top percentage of protein complexes (top SD fraction)

### Figure S12

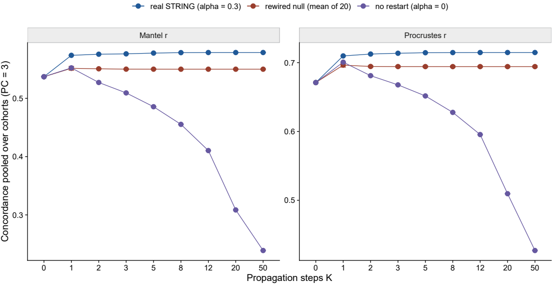

real STRING (alpha = 0.3)
rewired null (mean of 20)
no restart (alpha = 0)
Mantel r
Procrustes r
Concordance pooled over cohorts (PC = 3)
0.5
0.4
0.3
0 1 2 3 5 8 12 20 50
0.7
0.6
0.5
0 1 2 3 5 8 12 20 50
Propagation steps K

### Figure S13

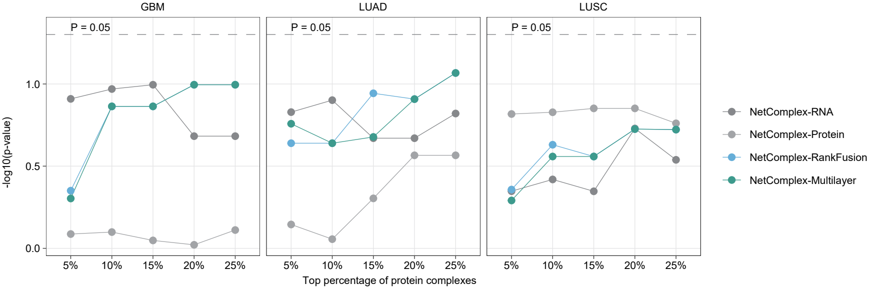

GBM
LUAD
LUSC
P = 0.05
P = 0.05
P = 0.05
-log10(p-value)
1.0
0.5
0.0
5% 10% 15% 20% 25%
5% 10% 15% 20% 25%
5% 10% 15% 20% 25%
Top percentage of protein complexes
NetComplex-RNA
NetComplex-Protein
NetComplex-RankFusion
NetComplex-Multilayer

### Figure S14

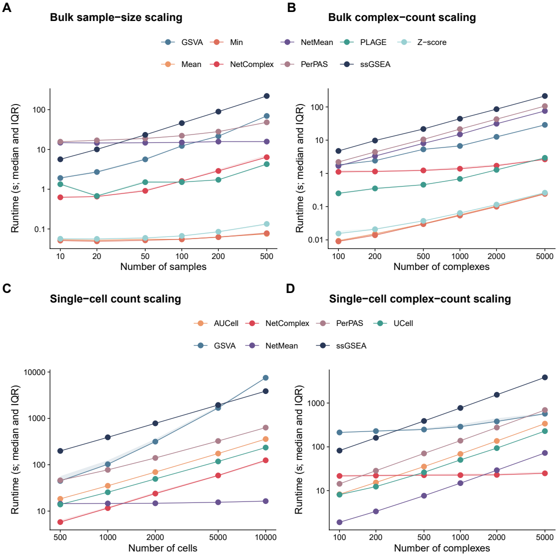

A
Bulk sample−size scaling
B
Bulk complex−count scaling
GSVA
Min
NetMean
PLAGE
Z−score
Mean
NetComplex
PerPAS
ssGSEA
Runtime (s; median and IQR)
100
10
1
0.1
10
20
50
100
200
500
Number of samples
Runtime (s; median and IQR)
100
10
1
0.1
0.01
100
200
500
1000
2000
5000
Number of complexes
C
Single−cell count scaling
D
Single−cell complex−count scaling
AUCell
NetComplex
PerPAS
UCell
GSVA
NetMean
ssGSEA
Runtime (s; median and IQR)
10000
1000
100
10
500
1000
2000
5000
10000
Number of cells
Runtime (s; median and IQR)
1000
100
10
100
200
500
1000
2000
5000
Number of complexes

### Figure S15

#### KIRC case−member expression

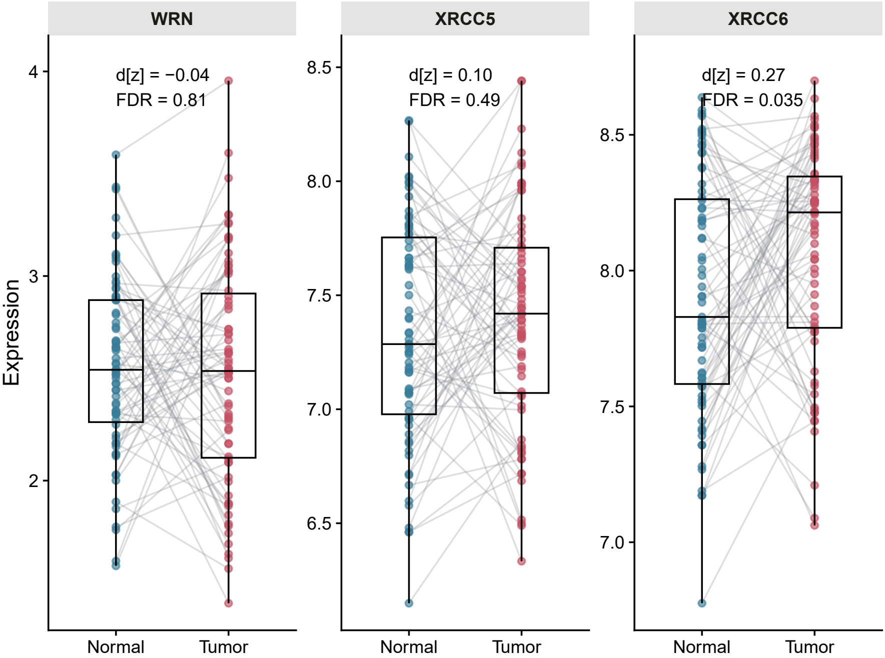

### Figure S16

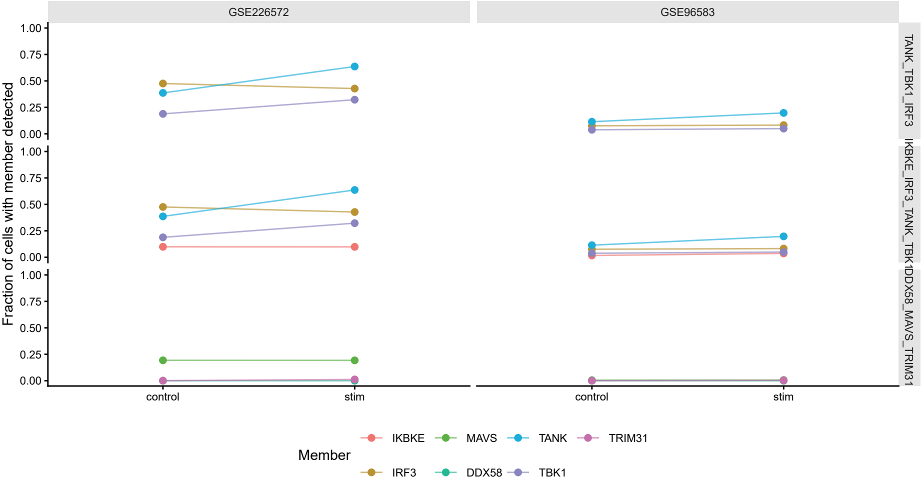

GSE226572
GSE96583
Fraction of cells with member detected
1.00
0.75
0.50
0.25
0.00
1.00
0.75
0.50
0.25
0.00
1.00
0.75
0.50
0.25
0.00
TANK_TBK1_IRF3
IKBKE_IRF3_TANK_TBK1
DDX58_MAVS_TRIM31
control
stim
control
stim
Member
IKBKE
IRF3
MAVS
DDX58
TANK
TBK1
TRIM31
