## Supplementary material for "NetComplex: estimating protein complex expression across transcriptomic and proteomic data": Figure S9

### Benchmark comparison in HuRI PPI network: mean concordance across CV thresholds

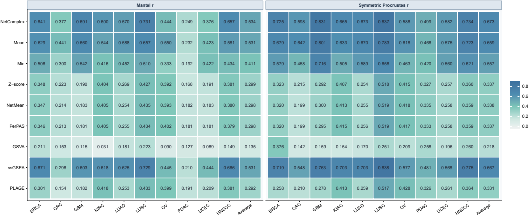


| | Mantel r | | | | | | | | | | |
|---|---|---|---|---|---|---|---|---|---|---|---|
| | BRCA | CRC | GBM | KIRC | LUAD | LUSC | OV | PDAC | UCEC | HNSCC | Average |
| NetComplex | 0.641 | 0.377 | 0.691 | 0.600 | 0.570 | 0.731 | 0.444 | 0.249 | 0.376 | 0.657 | 0.534 |
| Mean | 0.629 | 0.441 | 0.660 | 0.544 | 0.588 | 0.657 | 0.550 | 0.232 | 0.423 | 0.581 | 0.531 |
| Min | 0.506 | 0.300 | 0.542 | 0.416 | 0.452 | 0.510 | 0.333 | 0.192 | 0.422 | 0.434 | 0.411 |
| Z−score | 0.348 | 0.223 | 0.190 | 0.404 | 0.269 | 0.427 | 0.392 | 0.168 | 0.191 | 0.381 | 0.299 |
| NetMean | 0.347 | 0.214 | 0.183 | 0.405 | 0.254 | 0.435 | 0.393 | 0.182 | 0.183 | 0.380 | 0.298 |
| PerPAS | 0.346 | 0.213 | 0.181 | 0.405 | 0.255 | 0.434 | 0.402 | 0.181 | 0.181 | 0.379 | 0.298 |
| GSVA | 0.211 | 0.153 | 0.115 | 0.031 | 0.181 | 0.223 | 0.090 | 0.127 | 0.069 | 0.149 | 0.135 |
| ssGSEA | 0.671 | 0.296 | 0.603 | 0.618 | 0.625 | 0.729 | 0.445 | 0.210 | 0.444 | 0.666 | 0.531 |
| PLAGE | 0.301 | 0.154 | 0.182 | 0.418 | 0.253 | 0.433 | 0.399 | 0.191 | 0.209 | 0.381 | 0.292 |

| | Symmetric Procrustes r | | | | | | | | | | |
|---|---|---|---|---|---|---|---|---|---|---|---|
| | BRCA | CRC | GBM | KIRC | LUAD | LUSC | OV | PDAC | UCEC | HNSCC | Average |
| NetComplex | 0.725 | 0.598 | 0.831 | 0.665 | 0.673 | 0.837 | 0.588 | 0.499 | 0.582 | 0.734 | 0.673 |
| Mean | 0.679 | 0.642 | 0.801 | 0.633 | 0.670 | 0.783 | 0.618 | 0.466 | 0.575 | 0.723 | 0.659 |
| Min | 0.579 | 0.458 | 0.716 | 0.505 | 0.589 | 0.658 | 0.463 | 0.420 | 0.560 | 0.621 | 0.557 |
| Z−score | 0.323 | 0.215 | 0.292 | 0.407 | 0.254 | 0.518 | 0.415 | 0.327 | 0.257 | 0.360 | 0.337 |
| NetMean | 0.320 | 0.199 | 0.300 | 0.413 | 0.255 | 0.519 | 0.418 | 0.335 | 0.258 | 0.359 | 0.338 |
| PerPAS | 0.320 | 0.199 | 0.295 | 0.415 | 0.256 | 0.519 | 0.417 | 0.333 | 0.258 | 0.359 | 0.337 |
| GSVA | 0.376 | 0.142 | 0.159 | 0.154 | 0.170 | 0.251 | 0.209 | 0.258 | 0.196 | 0.260 | 0.218 |
| ssGSEA | 0.719 | 0.548 | 0.763 | 0.703 | 0.703 | 0.838 | 0.577 | 0.481 | 0.568 | 0.775 | 0.667 |
| PLAGE | 0.258 | 0.210 | 0.278 | 0.413 | 0.259 | 0.517 | 0.428 | 0.326 | 0.261 | 0.364 | 0.331 |
