## Supplementary Note for "NetComplex: estimating protein complex expression across transcriptomic and proteomic data"

**Supplementary Note 1. Single-cell data preprocessing**

Single-cell count matrices from GSE96583 and GSE226572 were processed with Seurat. Cells with 200–6,000 detected genes, at least 800 UMIs, and mitochondrial transcript proportions of ≤25% were retained. For dataset integration, 2,000 highly variable genes were selected per sample using the variance-stabilizing transformation method. Integration anchors were identified using Seurat’s CCA-based workflow (FindIntegrationAnchors), and batch-corrected expression values were generated using IntegrateData. The integrated expression matrix was scaled with ScaleData, regressing out total UMI counts and mitochondrial transcript proportion.

**Supplementary Note 2. Multi-omics extension**

When matched proteomic data are available, protein abundance information is incorporated in two ways. First, RNA and protein expression values are combined to define the restart vector:

$$q_{i}=w_{R}e_{i}+w_{P}f_{i}$$

where $e_{i}$ and $f_{i}$ are the rank-normalized RNA and protein values of gene $i$, and $w_{R}+w_{P}=1$. The default weights are $w_{R}=w_{P}=0.5$. The fused vector is then used as the restart vector for RWR.

Second, we evaluated a multilayer formulation in which RNA and protein measurements were represented as two coupled layers of the same PPI network. Corresponding RNA and protein nodes for each gene were connected by interlayer edges with a weight of 1. RWR was then performed on the coupled network, allowing signals to propagate both within and between the RNA and protein layers. The propagated scores from the two layers were subsequently combined into a single gene-level score for downstream complex scoring.

**Supplementary Note 3. Secondary biological and clinical validation**

For tumor–normal discrimination, we analyzed paired tumor and adjacent-normal samples from TCGA cohorts. For each method, complexes were ranked by the CV of their absolute scores and the top 5%, 10%, 15%, 20%, or 25% were retained. PCA was performed on the selected complex-score matrix, and the first principal component was oriented such that higher values corresponded to tumor samples. Discrimination was quantified by the AUC of the first principal component for tumor-normal labels and by the accuracy of two-cluster k-means clustering against these labels.

For pan-cancer analyses, we analyzed 14 TCGA tumor cohorts. Common complexes were retained across cohorts, and absolute complex-score matrices were filtered at the top 5%, 10%, 15%, 20%, or 25% CV fractions. After centering and scaling, PCA was performed, and sample-level silhouette widths were calculated from Euclidean distances on the first 50 principal components, using cancer type as the cluster label. Silhouette widths were averaged within each cancer type and then across cancer types.

For oncologic prognosis, each feature representation was evaluated in a leave-one-dataset-out design across available independent cohorts. All feature selection and model fitting steps were performed using the training datasets only. Within each training fold, features were filtered in three steps: the top 10,000 features by coefficient of variation (all features when fewer were available), the top 2,000 by absolute correlation with survival time, and the top 200 by univariable Cox P value. A Lasso-Cox model was then fitted, with λ selected by five-fold cross-validation. The resulting risk model was applied to the held-out dataset. Predictive performance was summarized by the concordance index. Four feature representations were compared: gene-level expression (raw expression; baseline) and complex scores from NetComplex, ssGSEA, and Mean. Overall survival was used as the endpoint for all cancer types except BRCA, for which event-free survival was used.

**Supplementary Note 4. Robustness analyses**

**PPI network choice**

To assess dependence on the PPI resource, we repeated the matched-proteome concordance benchmark using STRING, BioGRID, and HuRI networks while keeping the expression data, complex annotation, scoring procedure, and evaluation protocol unchanged. This analysis tested whether NetComplex performance was retained when the network differed in coverage and topology.

**Protein-complex annotation**

To evaluate sensitivity to protein-complex definitions, we repeated the matched-proteome concordance analysis using Complex Portal annotations in place of CORUM while retaining the STRING PPI network. The same ten CPTAC cohorts, CV-based feature-retention fractions, PCA procedure, and Mantel and Procrustes metrics were used. Thus, this analysis isolated the effect of complex annotation from that of network choice.

**Protein-complex size**

To determine whether performance depended on complex size, CORUM complexes were stratified into seven size categories: 1, 2, 3, 4, 5–7, 8–10, and ≥11 members. Within each category, matched-proteome concordance was evaluated separately using the same CV-based feature selection and sample-configuration concordance metrics. This analysis assessed whether the method remained informative for small complexes, large complexes, and singleton annotations.

**Feature-selection statistic**

To assess sensitivity to the feature-selection statistic, we repeated the matched-proteome concordance analysis by selecting complexes according to their across-sample standard deviation rather than coefficient of variation. For each method and cancer type, the top 5%, 10%, 15%, 20%, or 25% most variable complexes were retained based on standard deviation of the original signed complex scores. The same ten CPTAC cohorts, STRING PPI network, CORUM annotations, three-component PCA procedure, and Mantel and Procrustes concordance metrics were used. This analysis tested whether the observed concordance was retained when feature selection was based on variability rather than coefficient of variation.

**Supplementary Note 5. Parameter sensitivity**

We first assessed sensitivity to the restart parameter using α values of 0.1, 0.3, 0.5, 0.7, and 0.9. For each value, propagation was run until convergence using the same stopping criterion as the primary analysis, and matched-proteome concordance was evaluated across the ten CPTAC cohorts using the first three principal components and the top 5%, 10%, 15%, 20%, and 25% CV-ranked complex fractions. Concordance was maximal at α = 0.3 and remained close to this level at α = 0.5.

We then evaluated the sensitivity of NetComplex to propagation depth using fixed numbers of random-walk-with-restart (RWR) updates (K = 0, 1, 2, 3, 5, 8, 12, 20, and 50). K = 0 corresponds to ranked expression before network propagation. For each K, we calculated scores using the STRING network and compared matched transcriptomic–proteomic sample configurations across the ten CPTAC cohorts. To distinguish biological network effects from generic graph diffusion, the same analysis was repeated using 20 degree-preserving rewired STRING networks. Concordance was evaluated using the first three principal components and the top 5%, 10%, 15%, 20%, and 25% CV-ranked complexes.

**Supplementary Note 6. Score stability under cohort-composition and expression-noise perturbations**

To assess cohort-composition invariance, we repeatedly generated nested subsets containing 20%, 40%, 60%, 80%, or 100% of samples from CPTAC-KIRC cohort. For samples shared between each subset and the full cohort, we compared complex scores obtained from the subset with those obtained from the full dataset using Spearman correlation and mean absolute error. This analysis specifically tests whether a method’s score for a given sample changes when unrelated samples are added or removed from the cohort.

To evaluate robustness to expression noise, Gaussian perturbations were added independently to each gene, with noise standard deviations scaled relative to the gene-wise cross-sample standard deviation. Noise levels of 0, 0.25, 0.5, 1, 2, and 4 were examined. We compared the recovery of clean complex scores and sample-level geometric structure after perturbation for NetComplex, a noRWR version of NetComplex, and a degree-preserving RewiredPPI control. This analysis tested whether network propagation improves resilience to measurement noise beyond effects attributable to network degree structure.

**Supplementary Note 7. Multi-omics extension and survival evaluation**

Among the ten CPTAC cohorts with matched transcriptomic and proteomic profiles, five met the eligibility criterion of at least 20 overall-survival events after matching molecular profiles with clinical records: GBM (96 patients, 69 deaths), PDAC (102 patients, 75 deaths), LUAD (103 patients, 23 deaths), LUSC (102 patients, 24 deaths), and KIRC (98 patients, 20 deaths). Four representations were considered: transcriptomics-based NetComplex scores, proteomics-based NetComplex scores, a restart-vector fusion approach integrating RNA and protein information, and a multilayer network approach. For each representation, complexes were ranked by CV and the top 5%, 10%, 15%, 20%, or 25% were retained.

For survival evaluation, patients were partitioned into two groups using k-means clustering of the selected complex-score features (k = 2; nstart = 50). Overall-survival differences between clusters were assessed by the log-rank test. These analyses evaluate whether integrated complex-level representations capture clinically relevant patient heterogeneity beyond either molecular layer alone.

**Supplementary Note 8. Illustrative examples**

To show how much the members of a complex and their network neighbors each contribute to a NetComplex score, we examined one example complex in TCGA-KIRC. In NetComplex, the score of a gene depends on its own expression and on the expression of genes linked to it in the PPI network (Section 2.3.2). The tumor–normal difference in a complex score can therefore be divided into two parts: the part due to the expression of the complex members and the part due to genes outside the complex that are linked to the members. To highlight the contribution of these external genes, we chose a complex whose NetComplex score differed strongly between paired tumor and normal samples (standardized paired effect size ≥ 0.8 and Benjamini–Hochberg (BH)-adjusted p-value < 0.01), although the mean expression of its members did not (BH-adjusted p-value ≥ 0.05). Of the 86 complexes meeting these criteria, we selected the one with the largest difference.

For the single-cell case study, we used the interferon-stimulation datasets GSE96583 and GSE226572. In GSE96583, we selected complexes with a NetComplex AUC ≥ 0.80 for which all conventional comparators had AUCs < 0.60. For these complexes, we compared control and stimulated cells in both datasets with respect to the detection fraction of each member gene (the proportion of cells with non-zero expression) and cell-level NetComplex scores. Score changes between stimulated and control cells were decomposed in the same way, and the contribution of interaction partners outside the complex was expressed as a fraction of the total change.

**Supplementary Note 9. Runtime benchmarking**

We benchmarked wall-clock runtime on simulated bulk and single-cell expression matrices using the STRING PPI network. Bulk matrices contained Gaussian-distributed expression values, whereas single-cell matrices included dropout to emulate sparse expression profiles. Protein complexes were random sets of two to six genes sampled from the STRING gene set. For bulk data, nine methods were assessed: NetComplex, NetMean, PerPAS, Mean, Min, z-score, GSVA, ssGSEA, and PLAGE. Sample number was varied from 10 to 500 with 1,000 complexes fixed, and complex number was varied from 100 to 5,000 with 100 samples fixed. For single-cell data, NetComplex, NetMean, PerPAS, GSVA, ssGSEA, AUCell, and UCell were evaluated. Cell number was varied from 500 to 10,000 with 1,000 complexes fixed, and complex number was varied from 100 to 5,000 with 2,000 cells fixed.

The timed region included complex-definition parsing and score calculation but excluded expression-matrix and result-file input/output. Each method–configuration combination was run three times as independent jobs using one CPU on the same hardware class, with parallel numerical-library threads disabled. Median runtime and the interquartile range (IQR) were reported.

NetComplex runtime scaled approximately linearly with sample or cell number and was relatively insensitive to the number of protein complexes. With 1,000 complexes, NetComplex completed scoring of 500 bulk samples in 6.4 s and 10,000 single cells in 124.6 s. Although slower than simple aggregation methods, NetComplex was substantially faster than GSVA, ssGSEA, and several topology-aware methods, demonstrating its computational feasibility for large-scale transcriptomic analyses.

**Supplementary Note 10. Software implementation**

NetComplex was implemented as an installable Python package (netcomplex; Python ≥3.9) to enable application of the framework to user-supplied expression data. The package accepts a gene-by-sample expression matrix, a protein–protein interaction network, and a protein-complex membership table, and returns complex-by-sample scores, propagated gene-level scores, and complex-member coverage diagnostics. By default, it applies within-sample average-rank normalization, random walk with restart on an unweighted PPI network, and arithmetic mean aggregation across available complex members, consistent with the analyses reported here. User-accessible parameters include the restart probability, convergence tolerance, maximum iteration number, rank-handling rule, ranking direction, and an optional PPI edge-weight column. The package can be applied directly to bulk or single-cell expression matrices, and additionally provides multi-omics extensions for matched RNA–protein data.
